# Maternal piRNAs guide heterochromatin assembly at transposable elements in early *Drosophila* embryos

**DOI:** 10.64898/2026.12.22.776125

**Authors:** Carolus Chan, Kevin Wei, Doris Bachtrog

## Abstract

Heterochromatin protects the genome by silencing transposable elements (TEs), but how the early embryo identifies them remains unclear. Here, we show that maternally inherited Piwi-interacting RNAs (piRNAs) help specify these early targets in *Drosophila melanogaster*. We depleted Piwi in the maternal germline, reducing the supply of Piwi protein to the egg and altering its piRNA pool. By comparing piRNAs in unfertilized eggs with chromatin profiles from individual embryos, we found that TE families retaining abundant matching piRNAs still acquired focal heterochromatin before cellularization. Families that lost more piRNAs showed a greater reduction in heterochromatin. Changes in complementary piRNA abundance tracked both the change in focal H3K9me3 peak number and the change in heterochromatin enrichment across TE families. By cellularization, most early marks had disappeared, and even families that retained their piRNAs failed to develop normal heterochromatic domains. Maternal Piwi depletion also elevated transposon RNA in embryos, disrupted the transition from maternal to zygotic gene expression, and produced high rates of aneuploid embryos. These findings reveal a maternal contribution of piwi to genome defense and genome integrity and show that piRNAs deposited in the egg help determine where the embryo first assembles heterochromatin.

## Introduction

In the early *Drosophila* embryo, transposable elements (TEs) acquire heterochromatin while the zygotic genome is becoming transcriptionally active (Vastenhouw et al. 2019). How particular elements are recognized during this transition is unresolved. Pericentromeric heterochromatin contains many TE families of different ages interspersed with one another and with satellite DNA (Hoskins et al. 2002; Elgin and Reuter 2013). Once broad heterochromatic domains have formed, H3K9 trimethylation (H3K9me3) at an insertion could reflect direct targeting of that element or spreading from a nearby site. The period before cellularization offers a way to distinguish these possibilities (Yuan and O’Farrell 2016; Wei et al. 2021). In *D. miranda* embryos, H3K9me3 first appears as narrow peaks, predominantly within recently active retrotransposons, and subsequently extends into flanking sequence (Wei et al. 2021). Several of these early targets belong to TE families with abundant maternal Piwi-interacting RNAs (piRNAs).

The egg inherits both Piwi protein and piRNAs complementary to TEs from the mother (Brennecke et al. 2008). In the ovarian germline, piRNAs guide nuclear Piwi to complementary nascent TE transcripts and promote H3K9me3 deposition at the homologous loci (Sienski et al. 2012; Le Thomas et al. 2013). In *D. melanogaster*, reducing maternal Piwi weakened heterochromatin-dependent reporter silencing measured in adult offspring, suggesting that maternal depletion can have lasting effects on somatic chromatin (Gu and Elgin 2013). Degrading Piwi protein directly in embryos after egg laying allowed its embryonic function to be tested after the mother had already deposited her piRNAs. Under these conditions, H3K9me3 accumulation at active *roo* insertions was strongly reduced, although hatching rates were unaffected (Fabry et al. 2021). In *D. melanogaster*, embryos depleted of maternal Piwi show defects in chromatin organization and lose synchrony during the early nuclear divisions (Mani et al. 2014).

Our RNAi screen identified *piwi* as a maternal factor required for normal H3K9me3 accumulation at cellularization (Chan et al. 2026). RNAi against *piwi* in the maternal germline reduces the amount of Piwi protein deposited in the egg and alters the piRNA pool that the embryo inherits. Either change could contribute to the overall loss of H3K9me3. Here, we show that TE families do not lose their complementary piRNAs uniformly, and this variation provides a test of targeting specificity under reduced maternal Piwi. Families that retain abundant guides should still acquire focal H3K9me3 peaks, and families that lose more guides should show a greater reduction in early H3K9me3 enrichment.

To examine how maternal Piwi contributes to heterochromatin establishment and genome stability, we combined profiles of maternally deposited piRNAs with measurements of H3K9me3 and gene and TE expression across early development, and assessed individual embryos for chromosome segregation defects.

## Results

### Maternal Piwi depletion disrupts broad H3K9me3 accumulation at cellularization

To deplete maternal Piwi, we used the *nanos*-GAL4 driver to express a *piwi*-targeting shRNA in the female germline and collected embryos from these females after mating them to Canton-S males (Chan et al. 2026). RNA-seq confirmed that piwi RNA levels were 5-10-fold lower in ovaries and early embryos in knockdown vs. control genotypes (**Fig. S1; Table S1**). We profiled H3K9me3 in individual embryos at the syncytial blastoderm (stage 4) and at cellularization (stage 5), comparing maternal *piwi* knockdown with three control backgrounds: the *nos*-GAL4 driver alone, the UAS-*piwi*-shRNA responder alone, and Canton-S. At stage 4, chromosome-wide heterochromatin profiles showed little broad enrichment in either the three control backgrounds or the maternal piwi knockdown (**Fig. 1A**). By stage 5, all three controls had acquired broad H3K9me3 domains in repeat-rich pericentromeric regions, while knockdown embryos showed little enrichment in these regions (**Fig. 1B**). Aligning both stages to a common set of control stage-5 H3K9me3 peaks gave the same picture at finer scale: enrichment around these positions increased sharply between stages in all three controls, most strongly at TE-associated peaks, and stayed low after piwi knockdown (**Fig. 1C,D; Fig. S2**). Thus, broad heterochromatin domains fail to establish during cellularization if piwi is depleted from the maternal germline.

**Figure 1.**
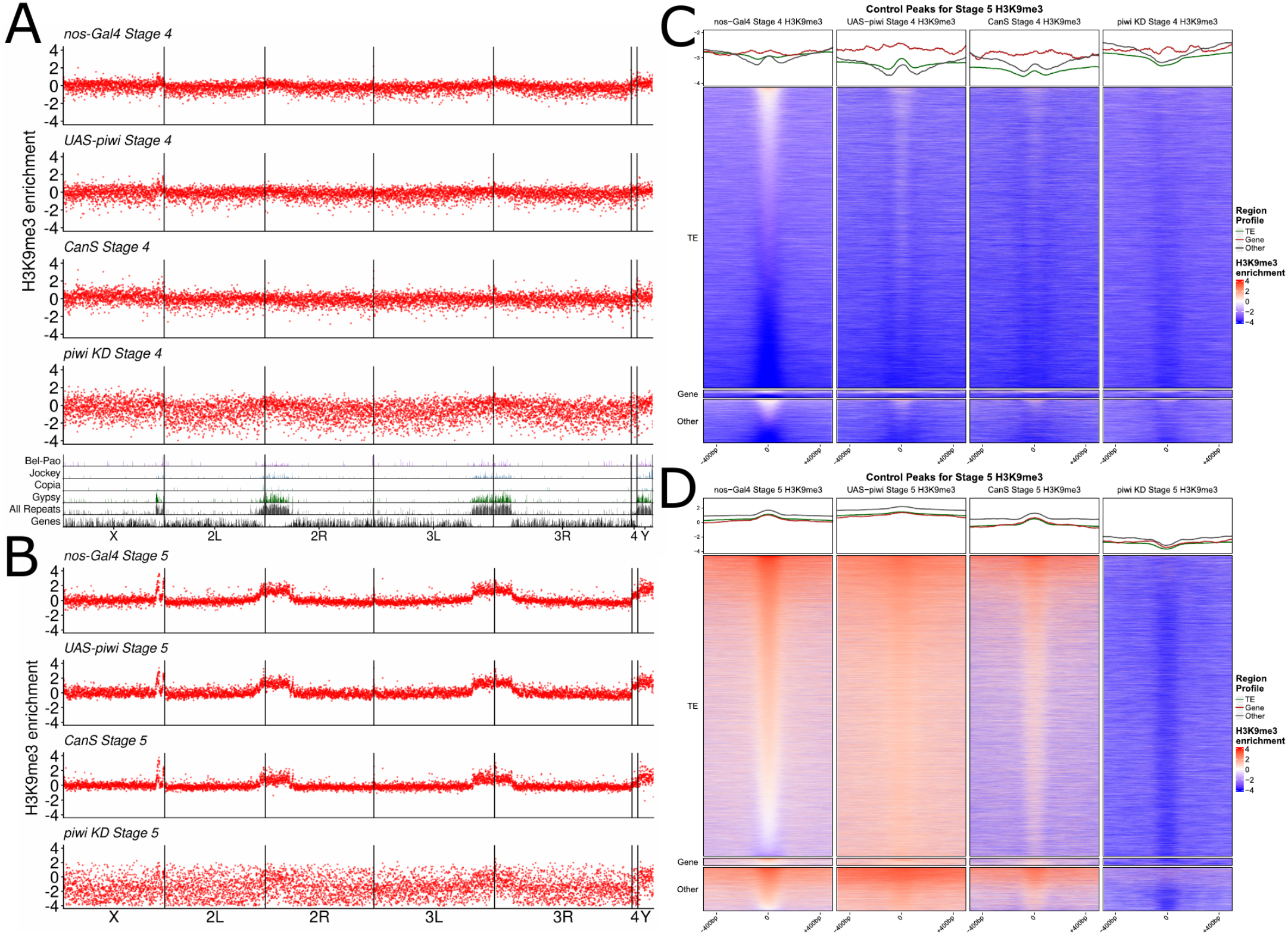
Broad H3K9me3 domains fail to form at cellularization after maternal *piwi* knockdown. (A,B) Chromosome-wide H3K9me3 enrichment in 20-kb windows at stage 4 (A) and stage 5 (B) in the three controls (nos-GAL4, UAS-*piwi*, and Canton-S) and maternal *piwi* knockdown. (C,D) H3K9me3 at stages 4 and 5, respectively, centered on control stage-5 peak positions. Rows are grouped by overlap with TEs, genes, or other intervals, including satellites, simple repeats, and intergenic sequence.

### Focal early H3K9me3 peaks form after piwi knockdown, but few persist through cellularization

At stage 4, 3,785 H3K9me3 peaks were detected in our control backgrounds (**Fig. 2A**), and 4,021 peaks were called in piwi knockdown embryos (**Fig. 2B**). The two sets shared 2,187 positions, with 1,598 called only in controls and 1,834 only after knockdown (**Fig. 2C,D**). The similar totals therefore conceal substantial redistribution of focal stage 4 peaks (see below). Stage-4 total H3 profiles across chromosomes and at control H3K9me3 peak positions are shown in **Figures S3–S6**.

**Figure 2.**
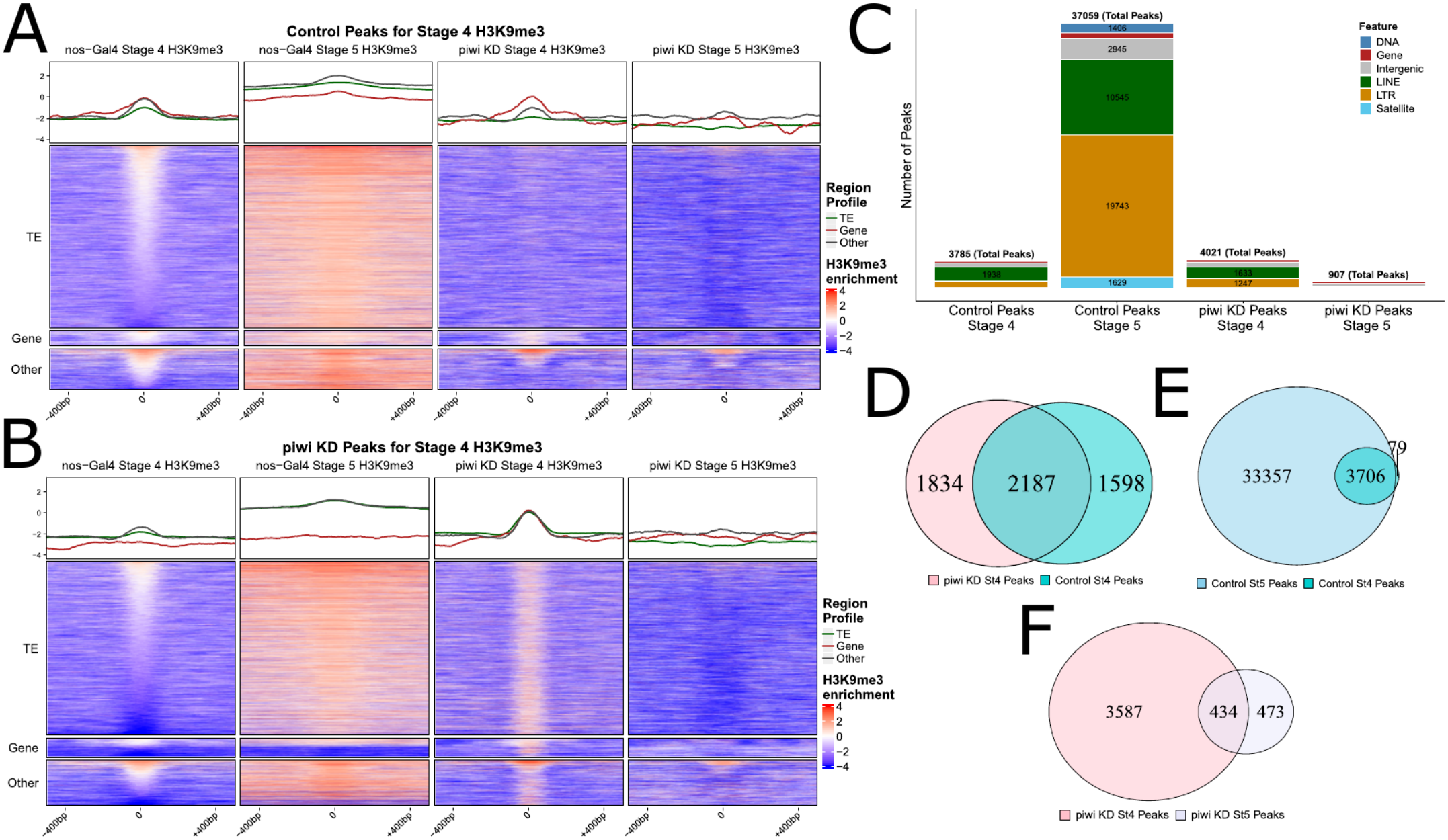
Focal stage-4 peaks form after knockdown, but few persist to stage 5. (A,B) Stage-4 and stage-5 H3K9me3 enrichment in driver controls and knockdowns at sites called as stage-4 peaks in controls (A) or knockdowns (B). (C) Peak counts by genotype, stage, and genomic feature. (D) Overlap of control and knockdown peaks at stage 4. (E,F) Overlap of stage-4 and stage-5 peaks within controls (E) and knockdowns (F).

Among early control H3K9me3 peaks, 3,706 of 3,785 (97.9%) overlapped a stage-5 control peak. H3K9me3 increased around their centers as well as in flanking sequence, and more than 33,000 additional heterochromatin peaks were detected at stage 5 in control embryos (**Fig. 2A,E**). Thus, almost all stage 4 focal H3K9me3 peaks develop into broad heterochromatin domains by stage 5. In contrast, most stage 4 peaks in piwi depleted embryos failed to establish broad heterochromatin during cellularization (**Fig. 2B**). After piwi knockdown, only 434 of 4,021 early peaks (10.8%) overlapped a stage-5 peak, and the total number of H3K9me3 peaks detected dropped to 907 (**Fig. 2B,C,F**). By cellularization, H3K9me3 enrichment had declined at the centers of the stage-4 peaks, and the flanking sequences showed little enrichment (**Fig. 2B**). Thus, piwi knockdown embryos lost most of the focal heterochromatin they had established at the syncytial blastoderm and failed to form broad H3K9me3 domains around those sites.

### Changes in inherited piRNAs track changes in focal H3K9me3 at stage 4

To test whether maternally deposited piRNAs help specify which TE families acquire early heterochromatin, we sequenced small RNAs in ovaries and from unfertilized eggs laid by driver-control and *piwi*-knockdown females and compared TE-family piRNA abundance with H3K9me3 profiles in early embryos of each genotype. Ovarian piRNA abundance tracked egg abundance across TE families in both genotypes, and piwi knockdown resulted in a broad reduction of the piRNA pool targeting TE families, with most showing fewer corresponding piRNAs in knockdown versus control ovaries and embryos (**Fig. 3A-C, Fig. S7, S8, Table S2**).

**Fig. 3.**
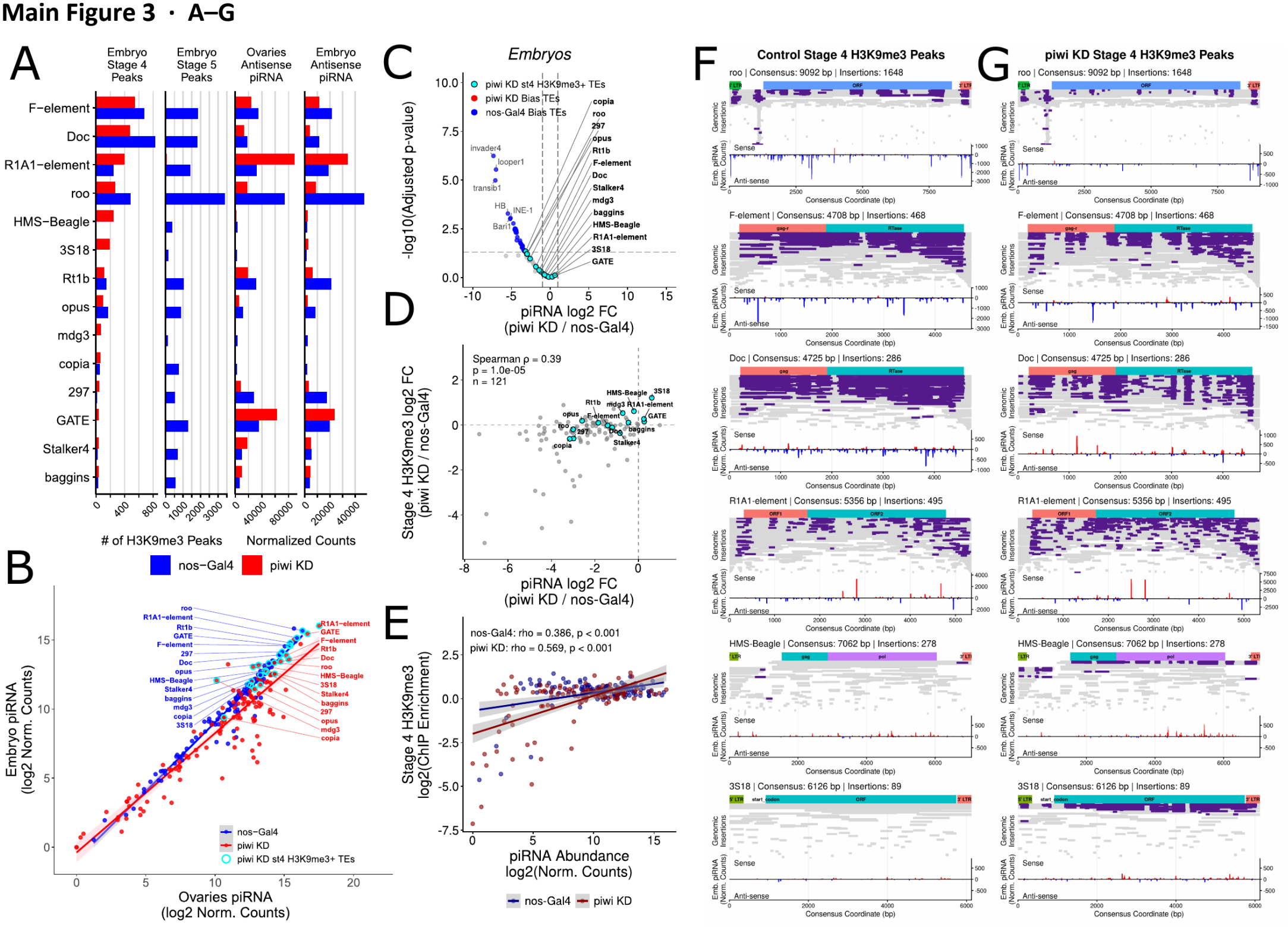
Changes in inherited piRNAs track early H3K9me3 targeting at TE families. (A) Peak counts at stages 4 and 5 and normalized antisense piRNA counts in ovaries and unfertilized eggs for the 14 TE families accounting for most stage-4 TE-associated peaks. Blue denotes driver controls and red denotes knockdowns. (B) Ovarian and egg piRNA abundance by family, with linear fits and 95% confidence intervals. (C) Differential piRNA abundance in unfertilized eggs. Families highlighted in red or blue have adjusted P ≤ 0.05 and |log₂ fold change| ≥ 1. Values of −log₁₀(adjusted P) above 10 are plotted at 10. (D) Each point is a TE family. The horizontal axis shows the knockdown-to-driver-control log₂ fold change in piRNA abundance in unfertilized eggs, and the vertical axis shows the knockdown-to-driver-control log₂ fold change in stage-4 H3K9me3 enrichment (121 families). The panel reports the Spearman rank correlation and nominal P value. (E) Stage-4 H3K9me3 enrichment plotted against embryo piRNA abundance for each TE family in driver controls and knockdowns, with linear fits and 95% confidence intervals. The panel reports Spearman rank correlations for each genotype. The corresponding ovarian comparisons for C–E are in Figure S8. (F,G) Individual insertions aligned to their TE consensus, with overlapping stage-4 peaks and strand-specific piRNA coverage in controls (F) and knockdowns (G). Sense and antisense coverage are red and blue, respectively. Coverage axes are scaled separately.

Across the 125 annotated TE families in *D. melanogaster*, the abundance of complementary piRNAs in eggs correlated with the number of stage-4 H3K9me3 enrichment and H3K9me3 peaks in both control and knockdown embryos (**Fig. 3A,E, Fig. S10;** Spearman ρ, P < 0.01 for all comparisons). The association weakened after adjusting for TE abundance but remained positive (**Fig. S11**, **Fig S12**). Thus, families with more complementary guides in the egg generally contributed more early peaks and heterochromatin enrichment.

To ask why particular elements still acquired focal H3K9me3 after maternal knockdown, we compared the stage-4 peaks at each TE family with the complementary piRNAs present in unfertilized eggs. Fourteen TE families accounted for 90% of stage-4 TE-associated peaks in the control or maternal *piwi* knockdown comparison (**Fig. 3A**). These TE families show high levels of piRNA counts in controls and piwi knockdown, in both the ovary and in embryos (**Figs. 3B**). As a group, these families had higher egg piRNA abundance than expected from 10,000 random sets of the same size, both in the driver control and after knockdown (one-sided permutation P = 0.0001 in each genotype, **Fig. S16**). Across the 14 peak-rich families, the median egg piRNA log₂ fold change after knockdown was less negative than expected for a random set of families (permutation P = 0.002, **Fig. S16**). These families thus combined a high starting abundance of maternal piRNAs with preferential retention of those piRNAs after piwi knockdown. Thus, even a family whose guide abundance declined in our piwi knockdowns could retain a large pool of complementary piRNAs in the egg.

We next asked whether the response of individual families to knockdown followed the changes in their complementary guides. Eggs from *piwi*-depleted mothers contained more antisense piRNAs matching the R1A1-element compared to controls, and their embryos acquired more focal R1A1-element peaks at stage 4 (**Fig. 3A, F, G**). HMS-Beagle and 3S18 likewise gained both complementary antisense piRNAs and stage-4 peaks. The response at *roo* was opposite. Its antisense piRNAs declined sharply in piwi knockdown eggs, and fewer H3K9me3 peaks formed at *roo* in those embryos. Similar declines were seen at the F element and Doc (**Fig. 3A, F, G**). Mapping peaks back to individual TE insertions showed that early heterochromatin peaks formed broadly across TE sequences (**Fig. 3F,G**).

Across TE families, knockdown-induced changes in maternally deposited piRNA abundance correlated positively with both the change in stage-4 H3K9me3 enrichment (Spearman ρ = 0.39, *P* = 1.0 × 10⁻⁵, *n* = 121) and the fold change in peak number (ρ = 0.40, *P* = 0.027, n = 30) (**Fig. 3D, Fig. S13**). Thus, families that lost more complementary piRNAs tended to show both weaker H3K9me3 enrichment and fewer focal heterochromatin peaks after maternal *piwi* knockdown. We next asked whether TE families that gained maternal piRNAs after *piwi* knockdown also retained H3K9me3 at cellularization. All 19 families with higher egg piRNA abundance after knockdown had lower stage-5 H3K9me3 enrichment than in driver controls, consistent with the reduction seen across 124 of 125 families (**Fig. S14**). R1A1-element illustrates the transition: its complementary piRNAs were 1.83-fold more abundant in knockdown eggs, and knockdown embryos had more R1A1-element peaks than controls at stage 4 (403 versus 246), but far fewer at stage 5 (80 versus 1,414; **Fig. 3A**). Thus, even families that gained both guides and focal H3K9me3 peaks early in development showed reduced heterochromatin enrichment by cellularization.

### Excess TE RNA in early *piwi*-knockdown embryos is largely maternal in origin

While *piwi*-knockdown embryos initiated focal heterochromatin at stage 4, they failed to establish broad heterochromatin domains at stage 5. Few embryos from *piwi*-knockdown mothers reached cellularization, and most of those that did appeared morphologically abnormal. To characterize these developmental defects, we examined genome-wide changes in RNA abundance during early embryogenesis in control and piwi knockdown embryos, and tested individual embryos for chromosome segregation defects (see below).

The primary role of piRNAs is to silence TE transcripts, and maternal piwi depletion resulted in increased TE RNA during early development (**Fig. 4**). However, TE transcripts were already elevated in knockdown ovaries and stage-2/3 embryos (before the zygotic genome is actively transcribed), and the abundance of individual TE families in the ovary closely correlates with their abundance in the early embryo, within each genotype (**Fig. 4A–C**). From stage 2/3 to late stage 4, median TE transcript abundance rose in both genotypes, but the increase was greater in controls (paired Wilcoxon test, adjusted *P* < 0.001). By late stage 4, the two medians had nearly converged (**Fig. 4A,D** and **Figs. S17-19**). These trajectories suggest that much of the initial excess of TE RNA in knockdown embryos was inherited from the mother. Thus, contrary to our expectation, the depletion of piRNAs in piwi knockdown embryos did not result in a corresponding increase in TE activity during early embryogenesis.

**Figure 4.**
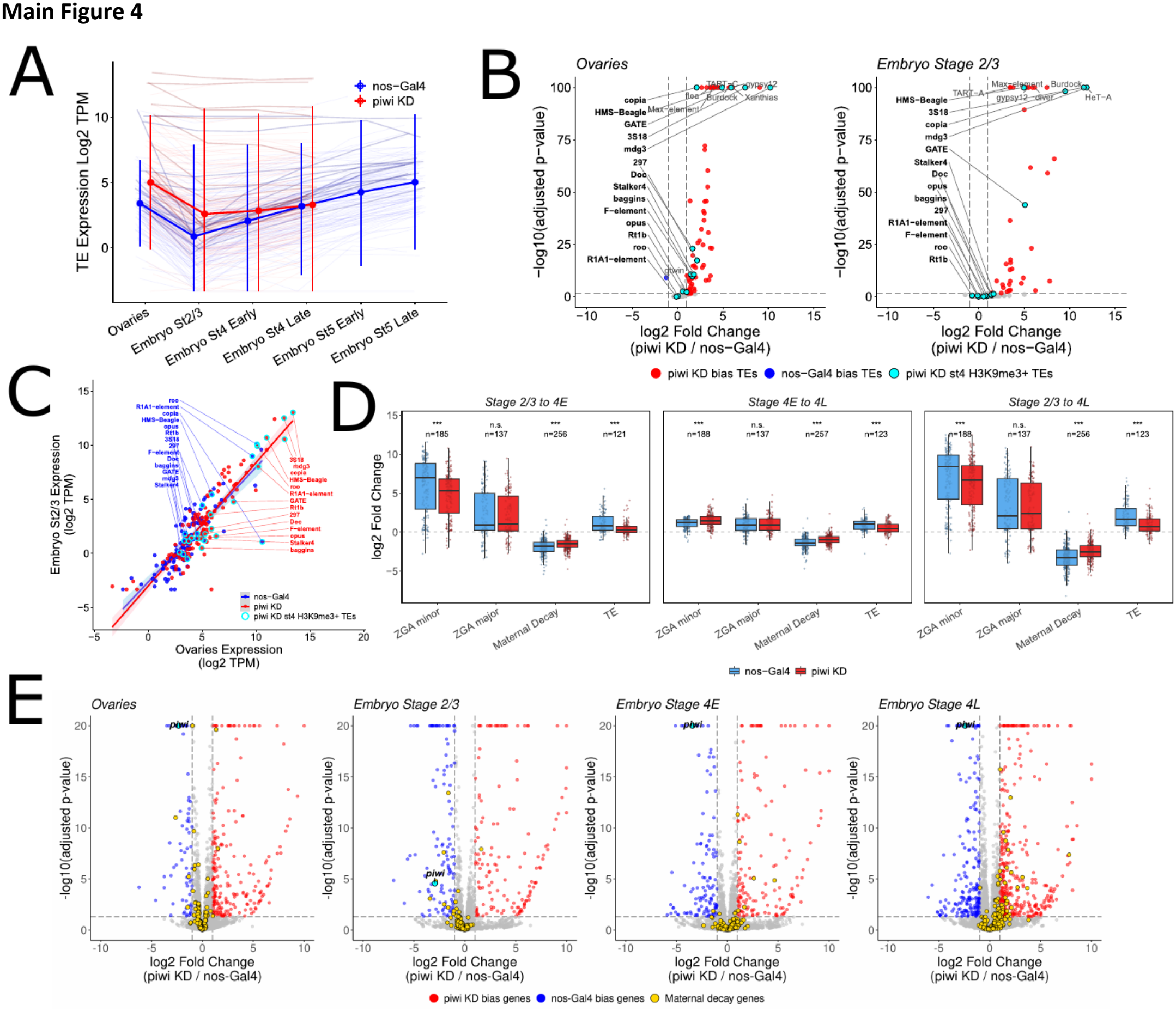
TE RNA accumulates early and maternal transcripts persist after knockdown. (A) Ovarian and embryonic TE RNA abundance (log₂ TPM, normalized to total gene RPK). Heavy lines connect family medians, thin lines show individual families, and bars span 1.5 times the interquartile range. Darker lines mark the 14 families from Figure 3A. Only controls were profiled at stage 5. (B,C) Differential TE abundance in ovaries and stage-2/3 embryos (B) and the correspondence between these samples by family (C). Cyan identifies the families highlighted in Figure 3A. Lines in C show linear fits with 95% confidence intervals. (D) Changes in the abundance of minor- and major-wave zygotic transcripts, maternal-decay transcripts, and TE RNA over the indicated intervals. Points represent individual genes or TE families. Asterisks indicate adjusted P < 0.001 in paired Wilcoxon signed-rank tests with Benjamini–Hochberg correction. (E) Differential host-gene expression by tissue or stage. Gold marks maternal-decay genes. In B and E, red and blue indicate higher abundance in knockdown and driver controls, respectively (adjusted P ≤ 0.05 and |log₂ fold change| ≥ 1).

### Maternal *piwi* knockdown alters the timing of minor zygotic genome activation and impairs maternal RNA clearance

To ask whether the smaller rise in TE RNA reflected a broader failure of zygotic genome activation (ZGA), we compared the developmental changes in genes assigned to the minor and major waves of ZGA (Pérez-Mojica et al. 2023). RNA levels of 188 minor-wave genes increased less from stage 2/3 to late stage 4 in knockdown embryos relative to control (paired Wilcoxon test, adjusted *P* < 0.001). The deficit was greatest by early stage 4, followed by a modestly greater increase in knockdowns from early to late stage 4. By contrast, the 137 major-wave genes showed no significant genotype difference in developmental fold-change over any interval examined through late stage 4 **(Fig. 4D).** This pattern is consistent with a delay in the minor wave of ZGA and provides limited evidence for a general failure to activate the zygotic genome in piwi mutants during early embryogenesis.

Maternal transcripts also persisted longer after piwi knockdown. Across 256 genes whose maternally deposited RNAs normally decay (Thomsen et al. 2010), transcript abundance declined less from stage 2/3 to late stage 4 in knockdown embryos than in controls (paired Wilcoxon test, adjusted *P* < 0.001, **Fig. 4D,E, Fig. S20, Fig. S21**). Previous work showed that the piRNA pathway promotes decay of maternal *nanos* RNA and that the PIWI-family protein *aubergine* directs the decay of additional maternal mRNAs (Rouget et al. 2010; Barckmann et al. 2015). Our time course shows that maternal RNA clearance is also impaired following *piwi* knockdown.

### A subset of *piwi*-knockdown embryos is aneuploid

Maternal Piwi depletion disrupts spindle organization and early nuclear divisions, and mutations in the piRNA-pathway genes *aubergine* and *armitage* cause chromatin bridges during chromosome segregation (Khurana et al. 2010; Mani et al. 2014). We therefore asked whether embryos from *piwi*-knockdown mothers showed evidence of aneuploidy, using read depth along each chromosome arm together with heterozygosity at informative SNPs in individual embryos. Six of 15 *piwi*-knockdown embryos showed a chromosome-wide or arm-wide coverage deficit and corresponding loss of heterozygosity, compared with none of six driver controls and none of six *HP1a*-knockdown embryos (**Fig. 5** and **Fig. S23**). Two knockdown SNP profiles were also consistent with possible haploidy (**Fig. S23**). In all embryos with chromosome or arm losses, informative SNPs indicated that the missing material was maternal. Read depth across affected autosomal regions was approximately half the expected diploid level, consistent with loss of the maternal copy in most nuclei. This pattern suggests that the chromosome (arm) losses arose during oogenesis or the first embryonic divisions.

**Figure 5.**
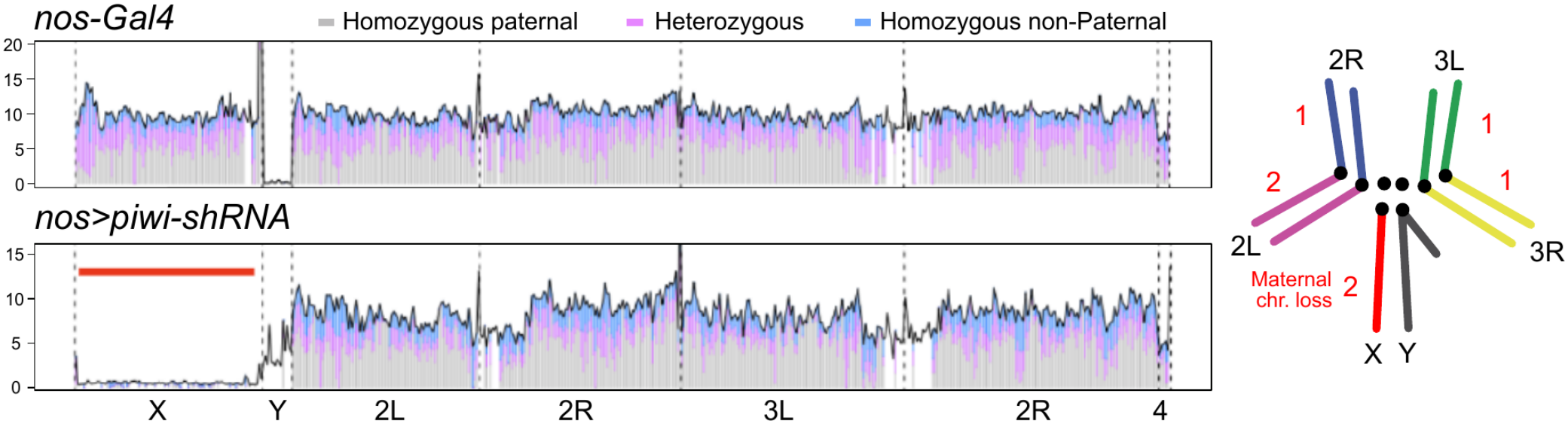
Aneuploidy in individual embryos from *piwi*-knockdown mothers. Left, chromosome coverage and SNP genotypes in a driver-control embryo and a knockdown embryo. Right, the chromosome arms affected by loss, with inferred parental contributions as indicated on the schematic. Six of 15 profiled knockdowns showed chromosome- or arm-wide deficits, compared with none of six driver controls and none of six HP1a knockdowns. Figure S23 gives the complete set of embryos analyzed.

## Discussion

Maternal *piwi* knockdown changed where heterochromatin first appeared in the embryo and whether it persisted to cellularization. At the syncytial blastoderm, knockdown and control embryos had similar numbers of focal H3K9me3 peaks, yet only about half of their peak positions were shared. Among TEs, this redistribution followed the change in the piRNAs that mothers deposited in their eggs. Families that retained abundant complementary piRNAs still acquired early peaks, even as other families lost them. By cellularization, however, most early peaks had disappeared from knockdown embryos, including at families that had retained their guides. Thus, a family’s representation in the maternal piRNA pool helps explain its initial recognition, while that recognition alone does not ensure that broad heterochromatin domains will form.

The clearest evidence for guide specificity comes from TE families that responded in opposite directions within the same embryos. Maternal piwi knockdown depleted antisense piRNAs complementary to *roo*, and fewer focal H3K9me3 peaks formed at *roo*. For R1A1-element, both complementary piRNAs and early peaks increased. Across families, changes in egg piRNA abundance tracked both the number of focal peaks and the level of H3K9me3 enrichment at stage 4. Earlier work in *D. miranda* showed that some of the first embryonic H3K9me3 peaks occur at recently active TEs with abundant maternal piRNAs (Wei et al. 2021). Our perturbation extends that observation by showing that when the inherited guide pool changes, the distribution of early heterochromatin changes with it.

What accounts for the much greater dependence on maternal Piwi at cellularization? In controls, 98% of early peaks overlapped a stage-5 peak, and H3K9me3 accumulated in the surrounding sequence. After knockdown, only 11% of stage-4 peaks overlapped a stage-5 peak, and broad pericentromeric heterochromatin domains failed to form. One possibility is that residual Piwi protein can support focal targeting at elements with abundant guides early on. As successive nuclear divisions increase the number of target copies in the embryo, the maternal supply of Piwi may become limiting. An embryonic requirement for the protein is consistent with the observation that degrading Piwi after egg laying, once the mother had deposited her piRNAs, reduced H3K9me3 at active *roo* insertions (Fabry et al. 2021).

Whether Piwi becomes limiting per nucleus in our embryos remains an open question. The abnormal development of the few knockdown embryos that reached cellularization could also contribute to the loss of broad heterochromatin domains. The timing of TE RNA accumulation points to an ovarian contribution to the embryonic phenotype. TE transcripts were already elevated in knockdown ovaries and stage-2/3 embryos. Over the subsequent interval to late stage 4, TE RNA increased more in controls, bringing the two genotypes closer together. Thus, much of the early TE transcript excess is likely due to a failure to suppress TEs in ovaries of our germline piwi knockdown. Host transcripts also revealed a change in developmental timing. Minor-wave zygotic genes showed a smaller initial rise followed by partial recovery, whereas major-wave genes showed comparable changes across *piwi* knockdown and controls through late stage 4. A clearer defect was the persistence of maternal RNAs that normally decay during this interval. The piRNA pathway has an established role in maternal mRNA clearance through *Aubergine* (Rouget et al. 2010; Barckmann et al. 2015). Our results extend the clearance phenotype to maternal *piwi* depletion, although the affected RNAs could persist indirectly as embryonic development is disrupted.

Aneuploidy provides a second indication of how early development goes wrong after maternal *piwi* depletion. Previous studies documented abnormal spindles and asynchronous nuclear divisions after maternal Piwi depletion, as well as chromosome segregation defects in other piRNA-pathway mutants (Khurana et al. 2010; Mani et al. 2014). Here, chromosome-wide or arm-wide losses of sequence coverage, together with loss of heterozygosity, identified aneuploidy in six of 15 knockdown embryos and in none of the six driver controls or six *HP1a* knockdowns. Increased aneuploidy is unlikely to simply result from impaired heterochromatin formation, since HP1a knockdowns also fail to establish broad heterochromatin domains during cellularization (Chan et al. 2026).

Together, our findings suggest that maternal Piwi plays an important role in transposon silencing, the maternal-to-zygotic transition, and chromosome stability as the embryo establishes its first heterochromatin domains.

## Materials and methods

### Fly strains, crosses, and sample collection

We crossed virgin *Drosophila melanogaster* females carrying the maternal germline *nos*-GAL4 driver to males carrying the UAS-*piwi*-shRNA responder at 25 °C. Virgin F₁ females carrying both transgenes were mated to Canton-S males. Virgin control females were mated to Canton-S males in parallel. The driver-only, responder-only, and Canton-S backgrounds served as chromatin controls. We used *nos*-GAL4 as the control for the RNA comparisons.

Approximately 200 adults from each final cross were placed in a collection cage. Embryos were collected on molasses–agar plates, aged to the target stage, hand-sorted, and frozen in liquid nitrogen. For ChIP-seq embryos were aged for 100 min (stage 4) and 130 min (stage 5). For the total RNA time course, embryos were aged for a total of 30 min (stage 2/3), 90 min (early stage 4), 110 min (late stage 4), 130 min (early stage 5), or 150 min (late stage 5). The knockdown time course extended through late stage 4. Ovaries from 5-day-old females were dissected in 1× PBS and frozen in liquid nitrogen for total RNA and small-RNA profiling. Unfertilized eggs were collected separately for small-RNA profiling.

### Single-embryo native ChIP and library preparation

We adapted the ultra-low-input native ChIP protocol of (Brind’Amour et al. 2015) for individual embryos. We used anti-H3K9me3 (Diagenode C15410056) or anti-H3 (Abcam ab1791) for pull-down, prepared libraries with the SMARTer ThruPLEX DNA-Seq kit (Takara R400674) and sequenced 2 × 150-bp reads on an Illumina NovaSeq X. For details on single-embryo native ChIP and library preparation see (Chan et al. 2026).

### Repeat annotation, ChIP read processing, and enrichment

We annotated the *D. melanogaster* BDGP Release 6 assembly with RepeatMasker (Smit et al. 2013), using sensitive mode (-s) and the version 10.2 canonical TE consensus library (-lib,(Ashburner et al. 2021)). We trimmed paired-end ChIP and input reads with Trim Galore using the Illumina adapter setting (Krueger 2026) and mapped each library to a combined *D. melanogaster* and spike-in reference with BWA-MEM at default settings (Li and Durbin 2009; Wei et al. 2021). Jobs were parallelized with GNU Parallel (Tange 2011). A custom Perl script assigned alignments to species and discarded ambiguous assignments. We sorted reads with SAMtools (Li et al. 2009), counted alignments in genomic windows with BEDTools coverage (-counts -sorted, (Quinlan and Hall 2010)), and counted fragments overlapping repeat annotations with featureCounts, allowing fractional assignment across reported alignments and overlapping features (-p --countReadPairs -M -O --fraction, (Liao et al. 2014)).

For each ChIP and input library, we calculated mean coverage in 100-kb windows and took the median across autosomal windows. We divided the interval counts in each library by its autosomal median, added 0.01 to each scaled count, and calculated enrichment as the ratio of the scaled ChIP value to its matched input value. Chromosome-wide profiles summarize enrichment in 20-kb windows. Peak-centered profiles are aligned to the specified reference positions and grouped by overlap with TEs, genes, or other genomic intervals.

### Peak calling and construction of the control reference

Within each genotype and developmental stage, we called H3K9me3 peaks with MACS3 callpeak, supplying replicate ChIP BAM files as treatment and their matched input BAM files as controls (Doherty et al. 2026). We used paired-end fragment mode, an effective genome size of 1.3 × 10⁸ bp, summit calling, and a q-value cutoff of 0.05 (-f BAMPE -g 1.3e8 --call-summits -q 0.05).

For each stage, we intersected peak calls from *nos*-GAL4, UAS-*piwi*, and Canton-S with BEDTools intersect. We retained intervals supported by at least two of the three genotypes. Coordinates were taken from *nos*-GAL4 where available and otherwise from UAS-*piwi*. We compared these stage-specific control reference sets with peaks called in the knockdown. Within each condition, persistence was calculated as the fraction of stage-4 peaks overlapping a stage-5 peak. For representative TE families, we displayed genomic insertions in consensus coordinates and marked the intervals overlapping stage-4 peaks (**Fig. 3F,G**).

### Total RNA sequencing and quantification

Each total RNA-seq replicate comprised five to six staged embryos or five ovaries. We extracted RNA with TRIzol, depleted ribosomal RNA, and prepared stranded libraries with the Illumina Stranded Total RNA Prep kit (20040529). Libraries were sequenced on an Illumina HiSeq 4000 with 2 × 100-bp reads. ChIP, total RNA, and small-RNA libraries were quantified using the Qubit dsDNA HS assay (Thermo Fisher Scientific Q32854) and assessed using the Bioanalyzer High Sensitivity DNA kit (Agilent 5067-4626) and qPCR at the UC Berkeley Functional Genomics Laboratory. Sequencing was performed at the Vincent J. Coates Genomics Sequencing Laboratory, UC Berkeley.

We trimmed paired-end RNA reads with Trim Galore (--illumina --paired) and aligned them with STAR (Dobin et al. 2013). We set --outFilterMultimapNmax and --winAnchorMultimapNmax to 1000, --alignIntronMax to 1, --outSAMmultNmax to -1, and --outSAMprimaryFlag to AllBestScore, and retained the NH, HI, AS, nM, and XS attributes in coordinate-sorted BAM files. We counted gene fragments with featureCounts using reverse-stranded counting (-p --countReadPairs -s 2). For TEs and repeats, we allowed fractional assignment of paired fragments mapping to multiple loci or overlapping multiple features (-p --countReadPairs -M -O --fraction).

For each gene, we divided fragment count by gene length in kilobases to obtain reads per kilobase (RPK). Gene TPM was 10⁶ × gene RPK divided by the sum of RPK across all genes in that library. For each TE family, we divided its count by consensus length in kilobases, then multiplied by 10⁶ and divided by the same gene RPK sum. We also calculated a per-copy TE expression measure by normalizing for genomic DNA coverage. Figure 4A,C displays TE abundance on the log₂ TPM scale.

### Differential expression, developmental gene sets, and enrichment analysis

For each tissue or stage, we combined gene counts and TE/repeat counts into a single matrix, rounding fractional TE/repeat counts to the nearest integer. We used DESeq2 (Love et al. 2014) to compare *piwi* knockdown with *nos*-GAL4 and used the same approach for developmental contrasts within each genotype. In the main figure, the differential-expression categories are defined by adjusted P ≤ 0.05 and |log₂ fold change| ≥ 1. Positive genotype fold changes indicate higher abundance in the knockdown.

We defined the maternal-decay set from class II transcripts in (Thomsen et al. 2010). We retained genes for which all probe sets were assigned to class II and whose abundance decreased at least twofold in unfertilized eggs (266 genes). Minor ZGA genes came from clusters 1–4 (214 genes) and major ZGA genes from cluster 5 (153 genes) of (Pérez-Mojica et al. 2023). For each developmental contrast in Figure 4D, we paired the stage-to-stage log₂ fold change of each gene or TE in the control with its change in the knockdown. We tested the paired differences with Wilcoxon signed-rank tests and applied the Benjamini–Hochberg correction. The n above each panel is the number of paired features in that comparison.

For Gene Ontology (GO) biological process enrichment, we grouped differentially expressed genes by tissue or stage and direction of change in the knockdown (DESeq2 adjusted P ≤ 0.05 and |log₂ fold change| ≥ 1). We converted gene symbols to FlyBase IDs, first matching current symbols and then unambiguous aliases. We analyzed each list with enrichGO in clusterProfiler using org.Dm.eg.db (Wu et al. 2021). The background comprised all protein-coding genes with a nonmissing DESeq2-adjusted P value for that stage. We tested terms containing 10–500 genes, corrected P values by the Benjamini–Hochberg method, and retained terms with adjusted P ≤ 0.05 as significant. Redundant terms were collapsed with simplify at a semantic similarity cutoff of 0.7 (Yu et al. 2010).

### Small-RNA sequencing, mapping, and normalization

We isolated small RNAs from 15 pairs of ovaries per isolation or from unfertilized eggs using the TraPR Small RNA Isolation Kit (Lexogen 128.24). We assessed isolated RNA with the Bioanalyzer Small RNA kit (Agilent 5067-1548) and prepared libraries with the Lexogen Small RNA-Seq Library Prep Kit (052.24). Libraries with excess adapters underwent additional Pippin Prep size selection at the UC Berkeley Functional Genomics Laboratory. Libraries were sequenced on the NovaSeq X with either 100-bp single-end or 2 × 50-bp paired-end reads.

Following (Chen et al. 2021), we trimmed reads with Trim Galore and aligned them with Bowtie (-v 1 -k 1, (Langmead et al. 2009)) to a library of *D. melanogaster* miRNAs, tRNAs, rRNAs, snRNAs, and snoRNAs from miRBase and Rfam. We aligned the remaining reads to the genome and classified genome-mapping reads of 23–30 nt as piRNAs. We used featureCounts with the repeat and gene annotations to count reads mapping to each feature.

To account for differences in small-RNA composition, we analyzed miRNA and TE-mapping piRNA counts jointly and identified conserved miRNAs with no significant difference in abundance between genotypes. For each library, G was the geometric mean of counts for these reference miRNAs. Normalized family-level piRNA abundance was 10³ × piRNA count/G. For strand-specific coverage at each TE consensus position, we used 10⁶ × the count at that base/G. Thus both displays use the same miRNA reference and differ in scale and resolution.

### TE-family comparisons

We compared ovarian and egg piRNA abundance across TE families. For the 14 families encompassing 90% of stage-4 TE-associated peaks in the control or knockdown comparison (Fig. 3A), we compared median normalized abundance and median log₂ fold change with the distributions obtained from 10,000 random sets of the same size, using one-sided permutation tests. Antisense counts are shown in Figure 3A and strand-specific coverage in Figure 3F,G. Differential piRNA abundance in Figure 3C was defined by adjusted P ≤ 0.05 and |log₂ fold change| ≥ 1.

For the 125-family analysis (Fig. S9, S10), we used rank correlations to relate egg piRNA abundance to stage-4 peak count after knockdown and to relate differences in piRNAs between genotypes to changes in H3K9me3 enrichment or peak count. Blank peak-count cells were coded as zero. Plots use log₂(count + 1) for absolute peak count and a pseudocount of 0.5 for peak-count ratios. The partial correlation accounts for genomic DNA coverage and annotated TE length. Each observation is a TE family, and correlation P values are nominal family-level tests.

### Inference of chromosome dosage and parental origin

We inferred chromosome and arm losses from coverage in ChIP input or whole-genome sequencing libraries from individual embryos. We aligned reads to the *D. melanogaster* genome with BWA and calculated per-base coverage with BEDTools genomeCoverageBed (-d -ibam). We genotyped the embryos and the Canton-S paternal strain with GATK HaplotypeCaller (McKenna et al. 2010; Poplin et al. 2017)and classified variants according to whether they were detected in Canton-S. The maternal chromosomes were recombinants of the driver and responder strains. Their haplotypes were unphased, variants could be shared with Canton-S, and embryo coverage was shallow. We therefore inferred parental origin from aggregate patterns across a chromosome arm.

At reduced autosomal coverage, a loss of heterozygosity accompanied by an excess of Canton-S variants supported maternal loss, whereas an excess of non-Canton-S variants supported paternal loss. In a Y-bearing embryo, absence of X coverage supported loss of the maternal X. We counted an embryo once when a loss spanned multiple arms. Profiles classified as possibly haploid were recorded separately.

## Supplementary Data

### Data availability

Sequencing data generated in this study have been deposited in NCBI under accession PRJNA1536651. Analysis code is available at https://github.com/caroluscha/maternal-heterochromatin-factors-KD.

## Acknowledgments

We thank the Bloomington Drosophila Stock Center for fly stocks, the UC Berkeley Functional Genomics Laboratory for library quality control, and the Vincent J. Coates Genomics Sequencing Laboratory at UC Berkeley for sequencing.

## Author contributions

K.W., C.C. and D.B. designed the study. C.C. and K.W. performed the experiments. C.C. and K.W. analyzed the data. C.C., K.W. and D.B. wrote the manuscript. During the preparation of this manuscript, the authors used ChatGPT to improve readability and clarity. After using this tool, the authors reviewed and edited the content as needed and take full responsibility for the content of the publication.

## Supplementary figures

**Figure S1.**
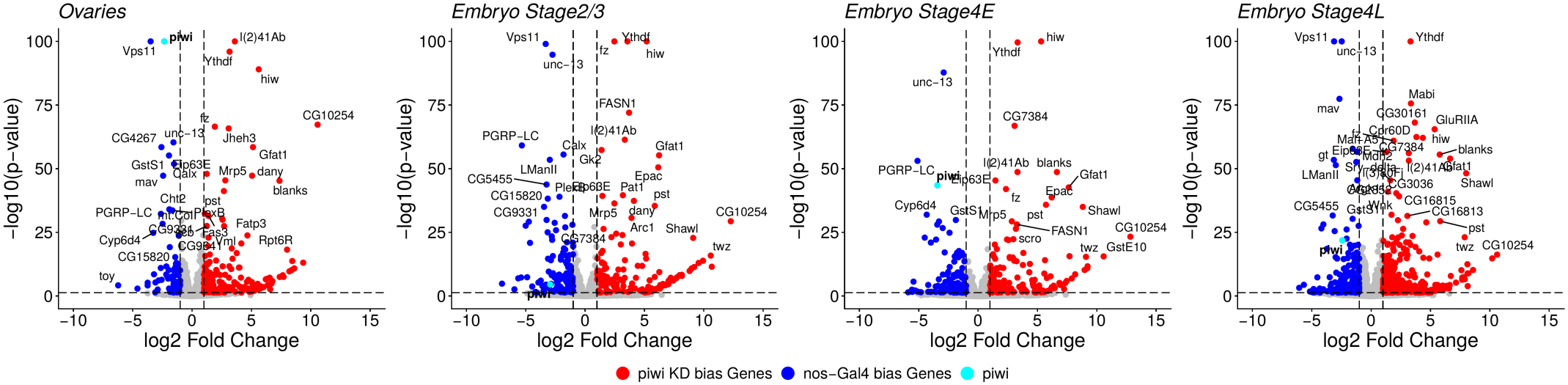
Host-gene expression differences between genotypes. Differential expression in ovaries, stage-2/3 embryos, and early and late stage-4 embryos. Each point represents a gene. Red and blue identify higher abundance in knockdown and driver controls, respectively. The cyan point marks *piwi*.

**Figure S2.**
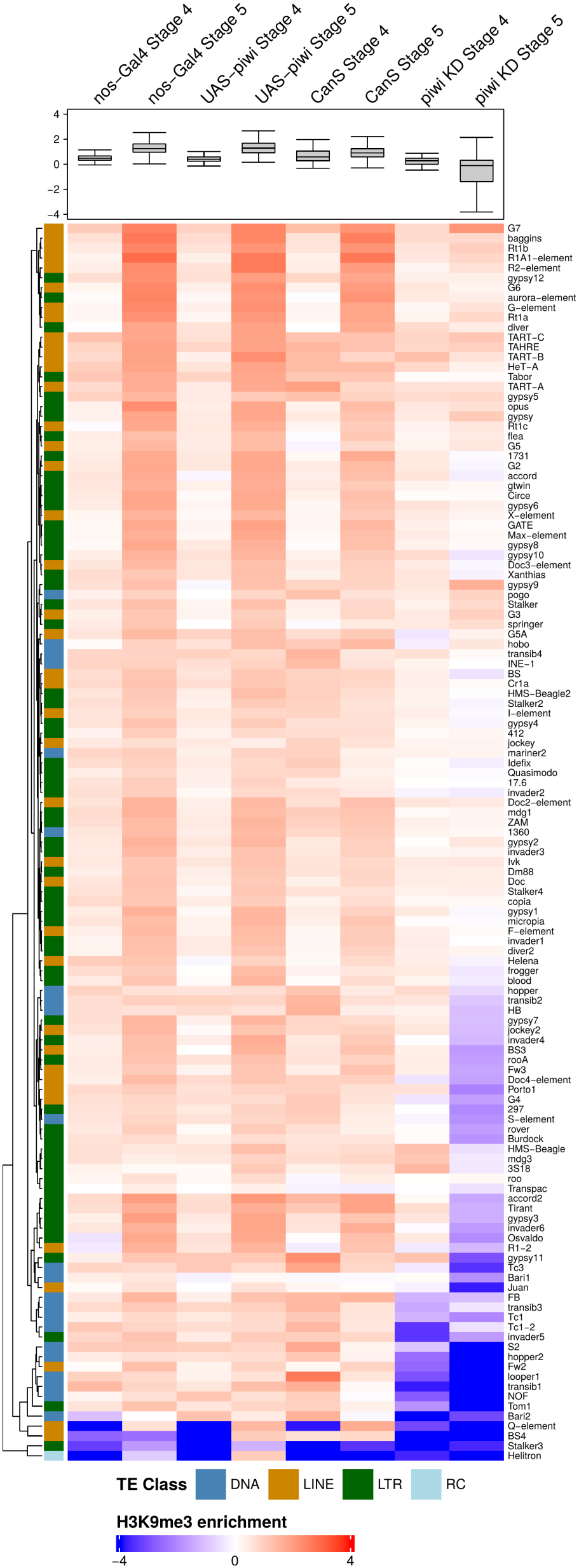
H3K9me3 enrichment across TE families at stages 4 and 5. Rows show individual TE families. Columns show stage-4 and stage-5 samples from the driver-only, responder-only, and Canton-S controls and the maternal knockdown. Color indicates H3K9me3 enrichment. The side bar identifies TE class, and boxplots summarize each column.

**Figure S3.**
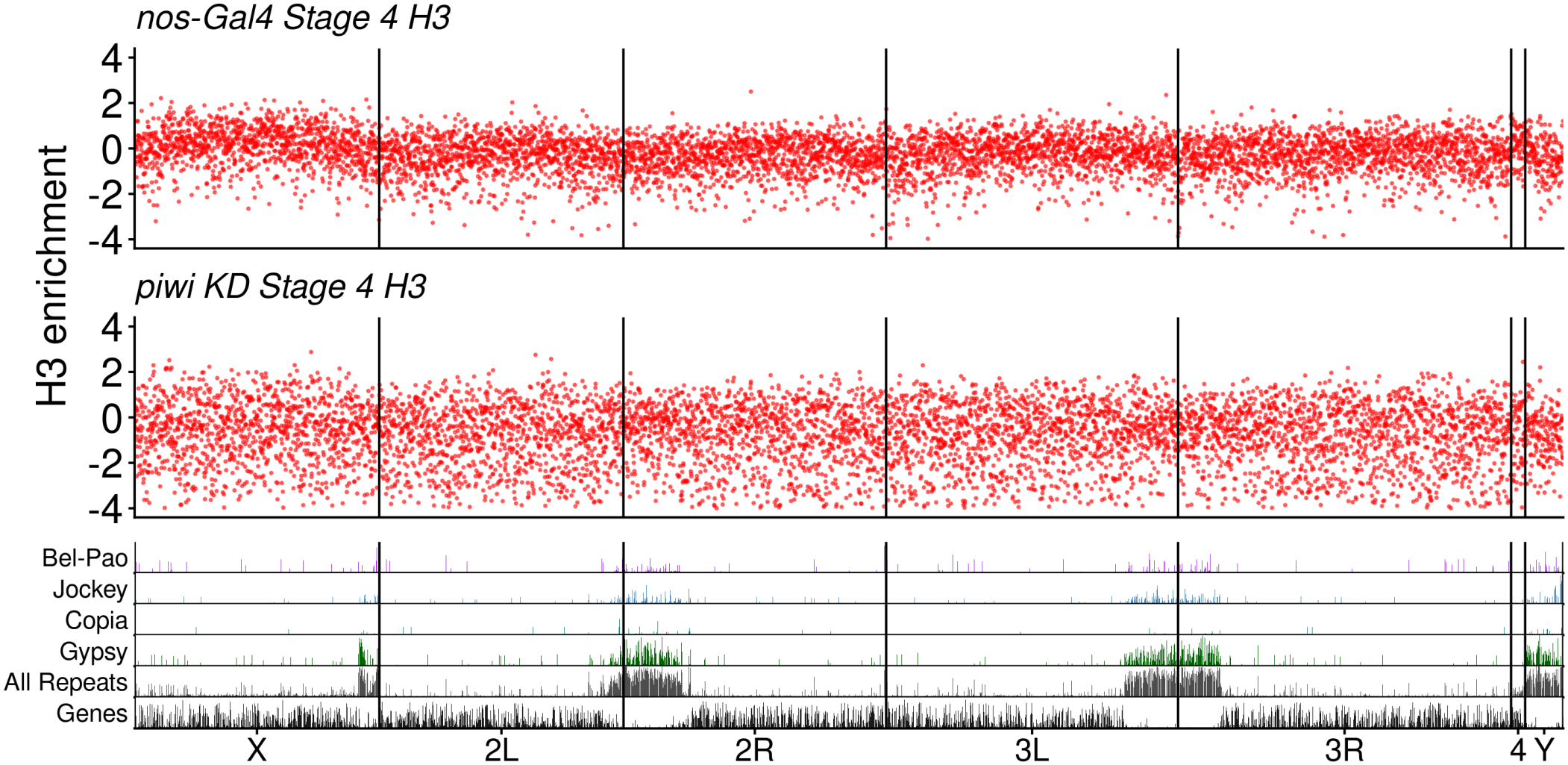
Chromosome-wide total H3 at stage 4. Total H3 enrichment across chromosomes in 20-kb windows in stage-4 driver-control and knockdown embryos. Genomic feature-density tracks appear beneath the two profiles.

**Figure S4.**
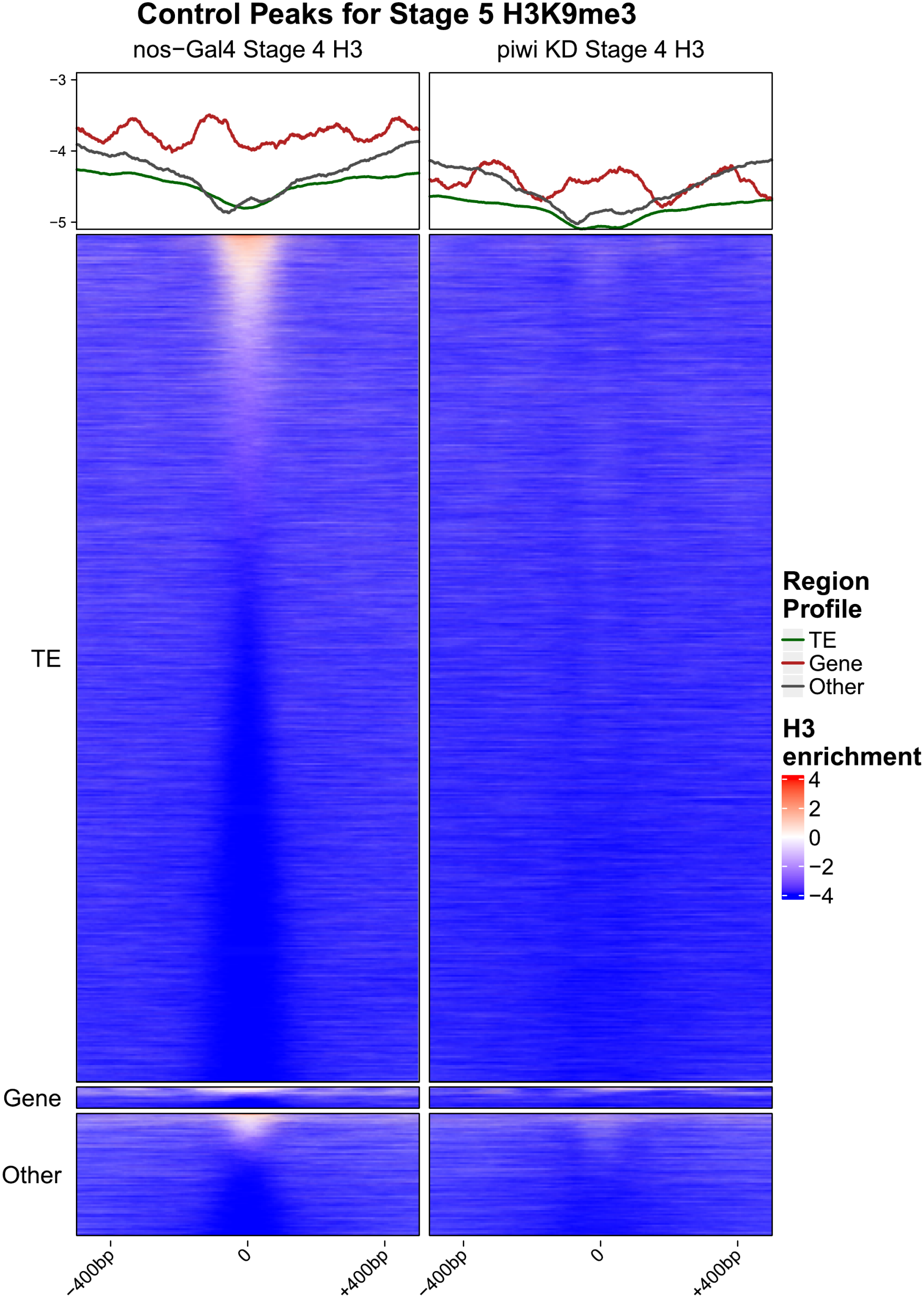
Stage-4 total H3 at control stage-5 H3K9me3 peaks. Total H3 in stage-4 driver-control and knockdown embryos, centered on sites with H3K9me3 peaks in stage-5 controls. Profiles and heatmaps are grouped by overlap with TEs, genes, or other intervals. Distance is measured relative to the peak center.

**Figure S5.**
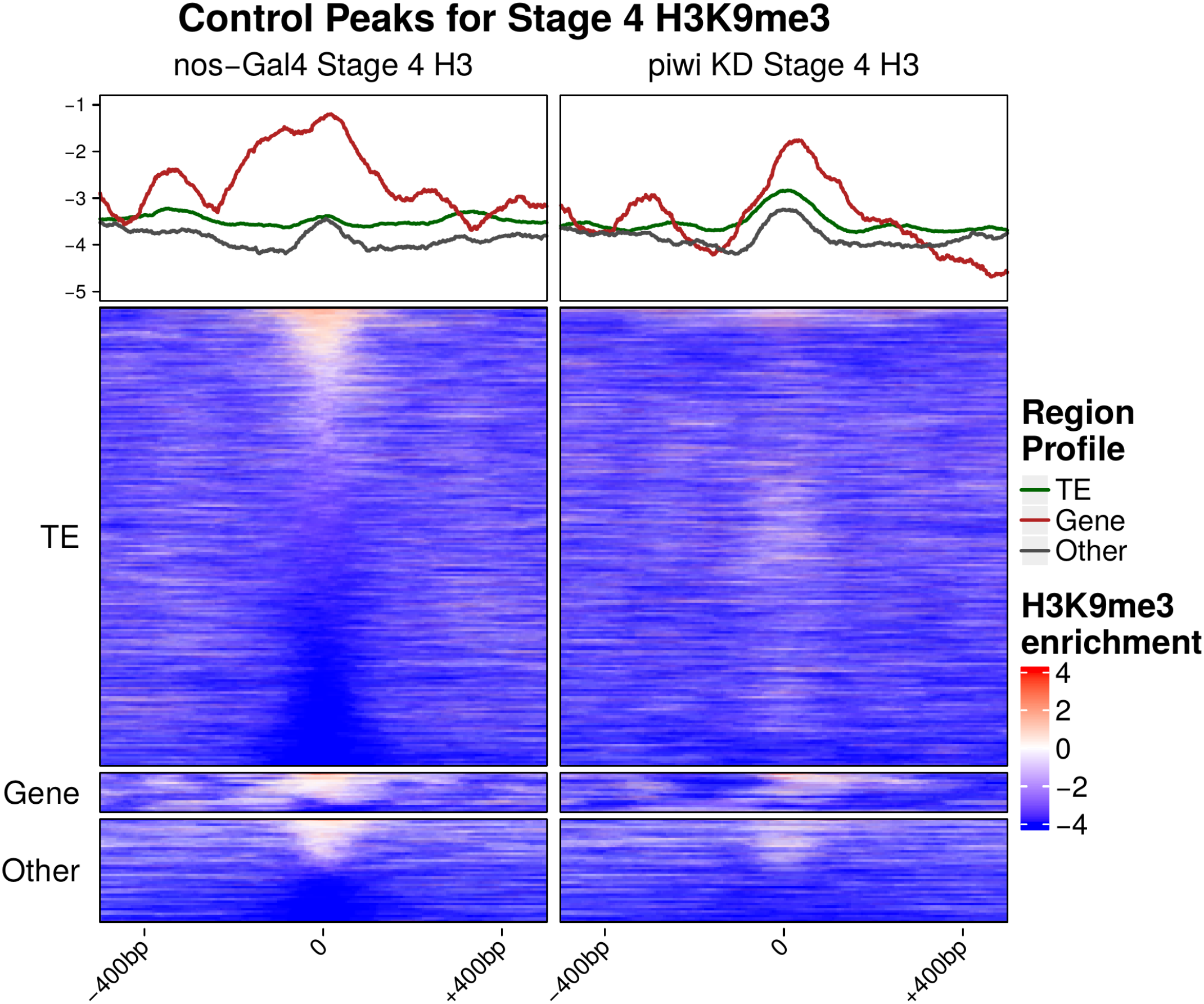
Stage-4 total H3 at control stage-4 H3K9me3 peaks. Total H3 in stage-4 driver-control and knockdown embryos, centered on stage-4 control H3K9me3 peaks. The color scale reports H3 enrichment. The upper profiles summarize the TE, gene, and other intervals shown below.

**Figure S6.**
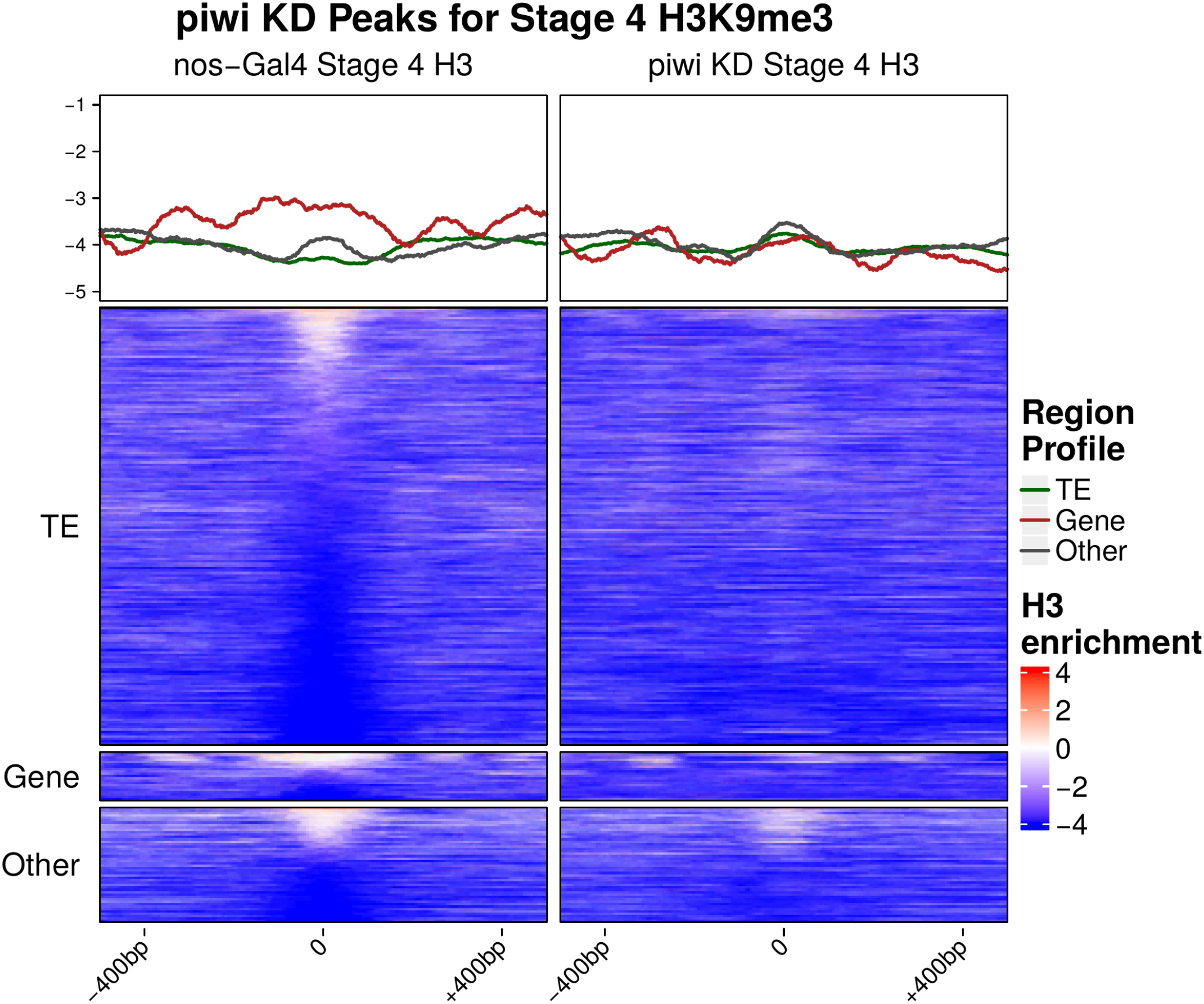
Stage-4 total H3 at *piwi* stage-4 H3K9me3 peaks. Total H3 in stage-4 *piwi* knockdown and driver-control, centered on stage-4 *piwi* knockdown H3K9me3 peaks. The color scale reports H3 enrichment. The upper profiles summarize the TE, gene, and other intervals shown below.

**Figure S7.**
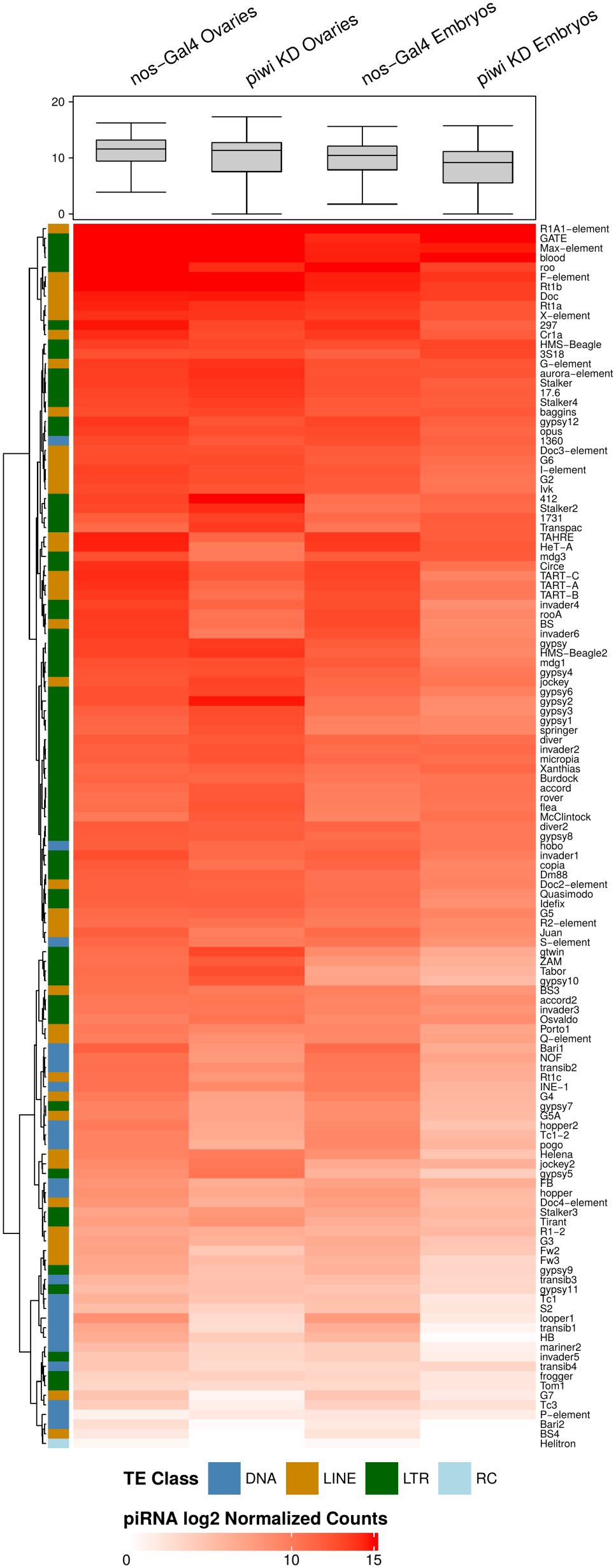
TE-mapping piRNAs in ovaries and unfertilized eggs. Rows show TE families and columns show driver-control and knockdown ovaries and unfertilized eggs. Color indicates log₂ normalized piRNA counts. The side bar identifies TE class. Boxplots summarize the distributions across families.

**Figure S8.**
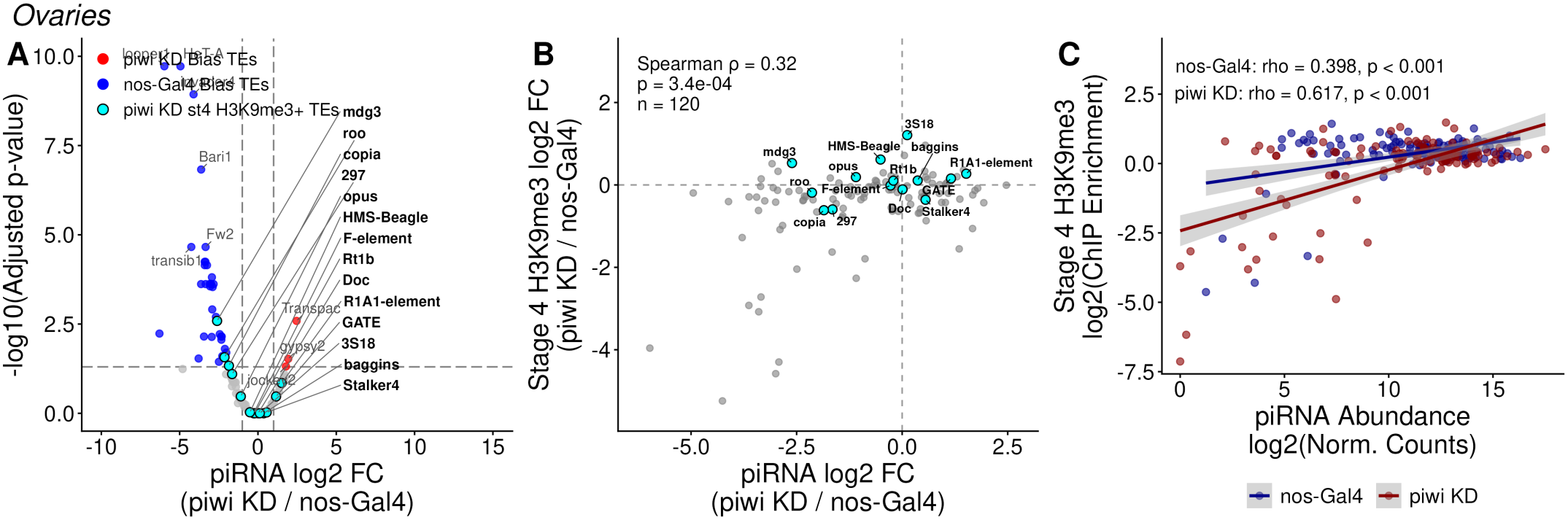
Ovarian piRNA responses to maternal *piwi* knockdown. (A) Differential piRNA abundance in ovaries. Families highlighted in red or blue have adjusted P ≤ 0.05 and |log₂ fold change| ≥ 1, and cyan marks the *piwi* KD stage-4 H3K9me3+ TEs. (B) Each point is a TE family. The horizontal axis shows the knockdown-to-driver-control log₂ fold change in ovarian piRNA abundance, and the vertical axis shows the knockdown-to-driver-control log₂ fold change in stage-4 H3K9me3 enrichment (120 families). The panel reports the Spearman rank correlation and nominal P value. (C) Stage-4 H3K9me3 enrichment plotted against ovarian piRNA abundance for each TE family in driver controls and knockdowns, with linear fits and 95% confidence intervals. The panel reports Spearman rank correlations for each genotype. Figure 3C–E shows the corresponding egg comparisons.

**Figure S9.**
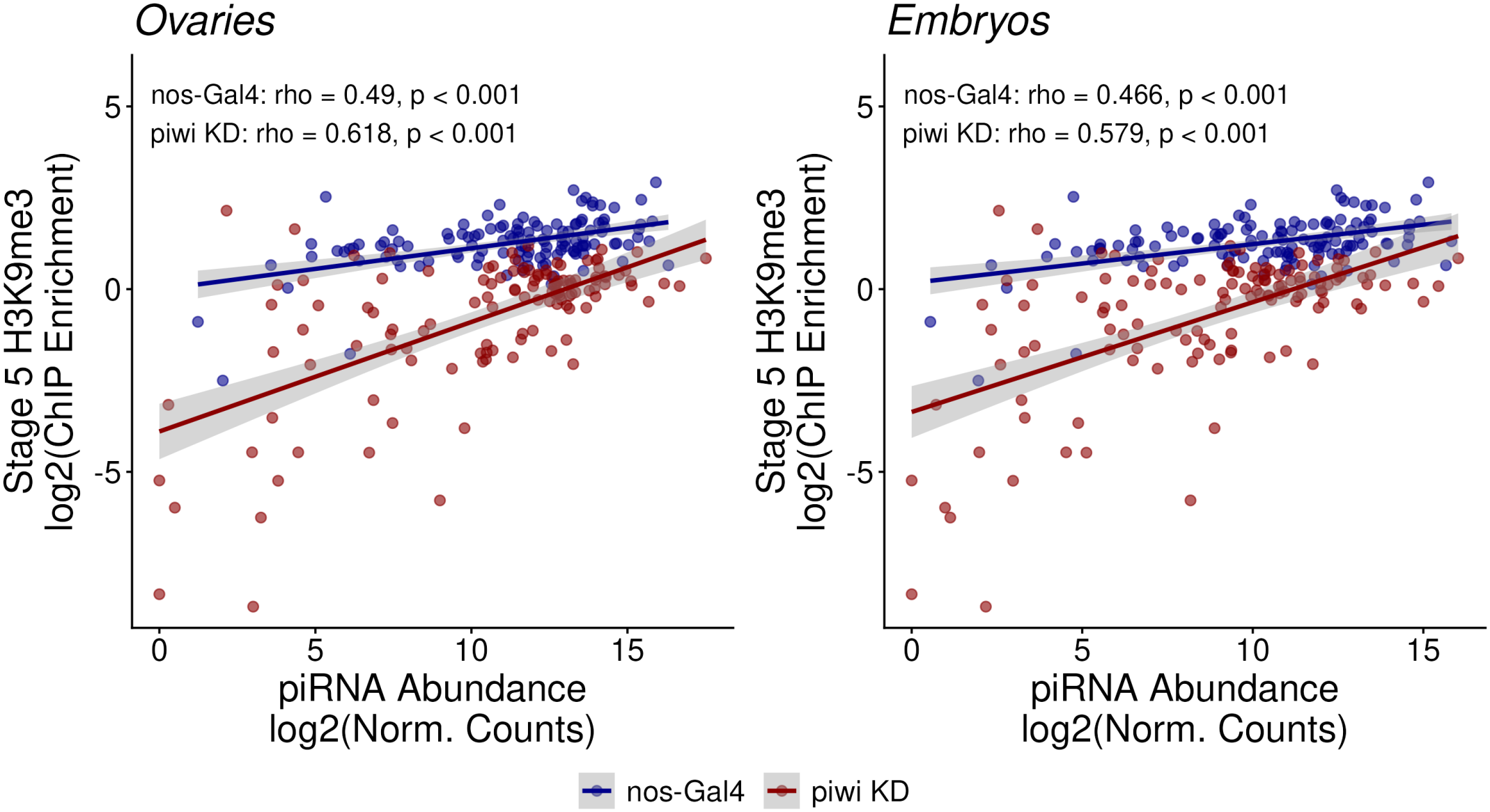
TE-family piRNA abundance and stage-5 H3K9me3 enrichment. Each point is a TE family in driver controls (blue) or piwi knockdowns (red), plotted for ovarian (left) and egg (right) piRNAs. Lines show linear fits with 95% confidence intervals; Spearman correlations are reported for each genotype.

**Figure S10.**
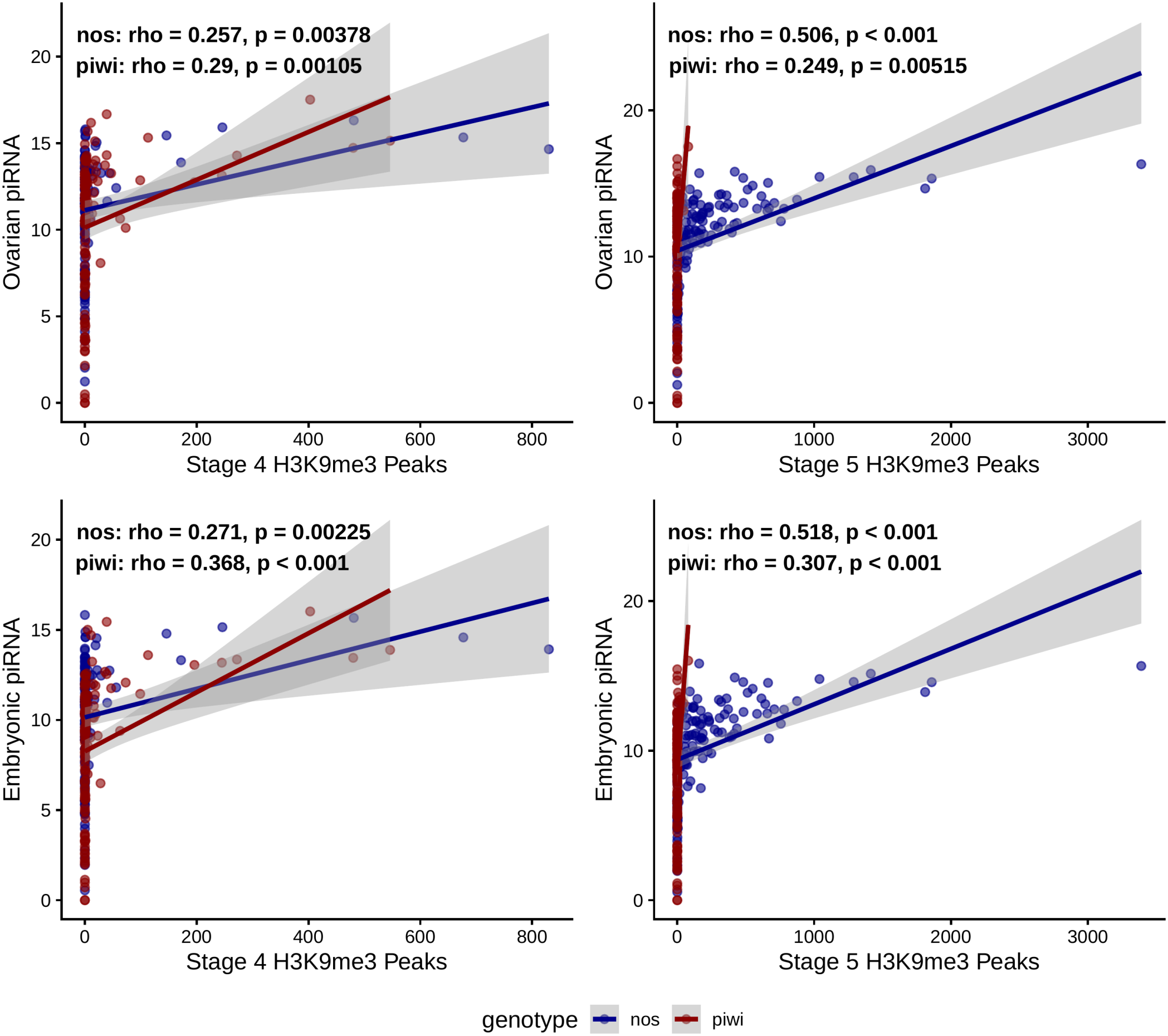
TE-family piRNA abundance and embryonic H3K9me3 peak number. Peak counts at stages 4 and 5 are plotted against ovarian or egg piRNA abundance for each TE family. Colors distinguish driver control and knockdown. Each plot reports the correlation for each genotype.

**Figure S11.**
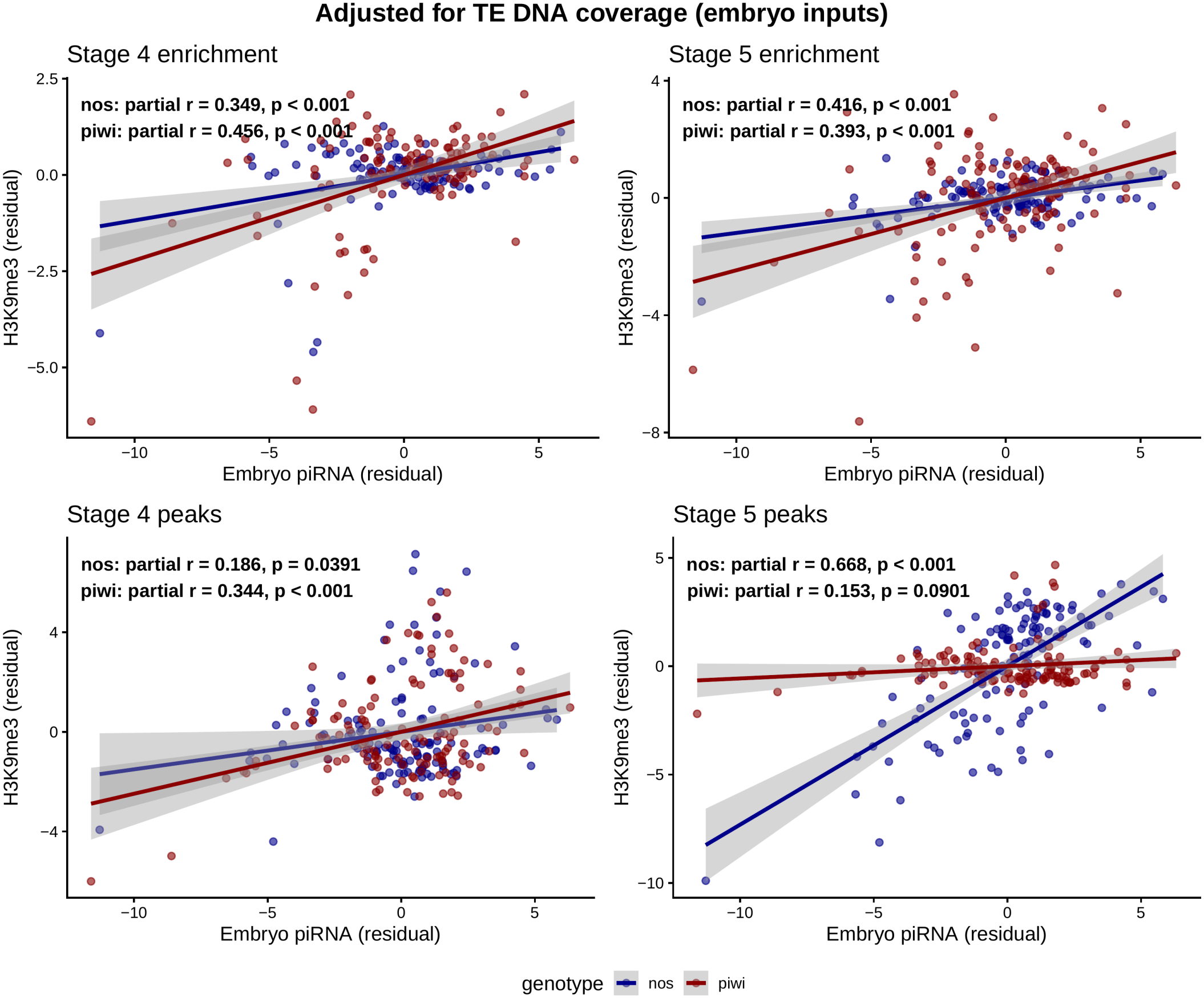
TE-family piRNA abundance and embryonic H3K9me3 Adjustment for genomic DNA coverage. Stage-4 and stage-5 H3K9me3 enrichment and peak counts are compared with egg piRNA abundance after adjustment for genomic DNA coverage. Each panel reports the genotype-specific partial correlation and P value.

**Figure S12.**
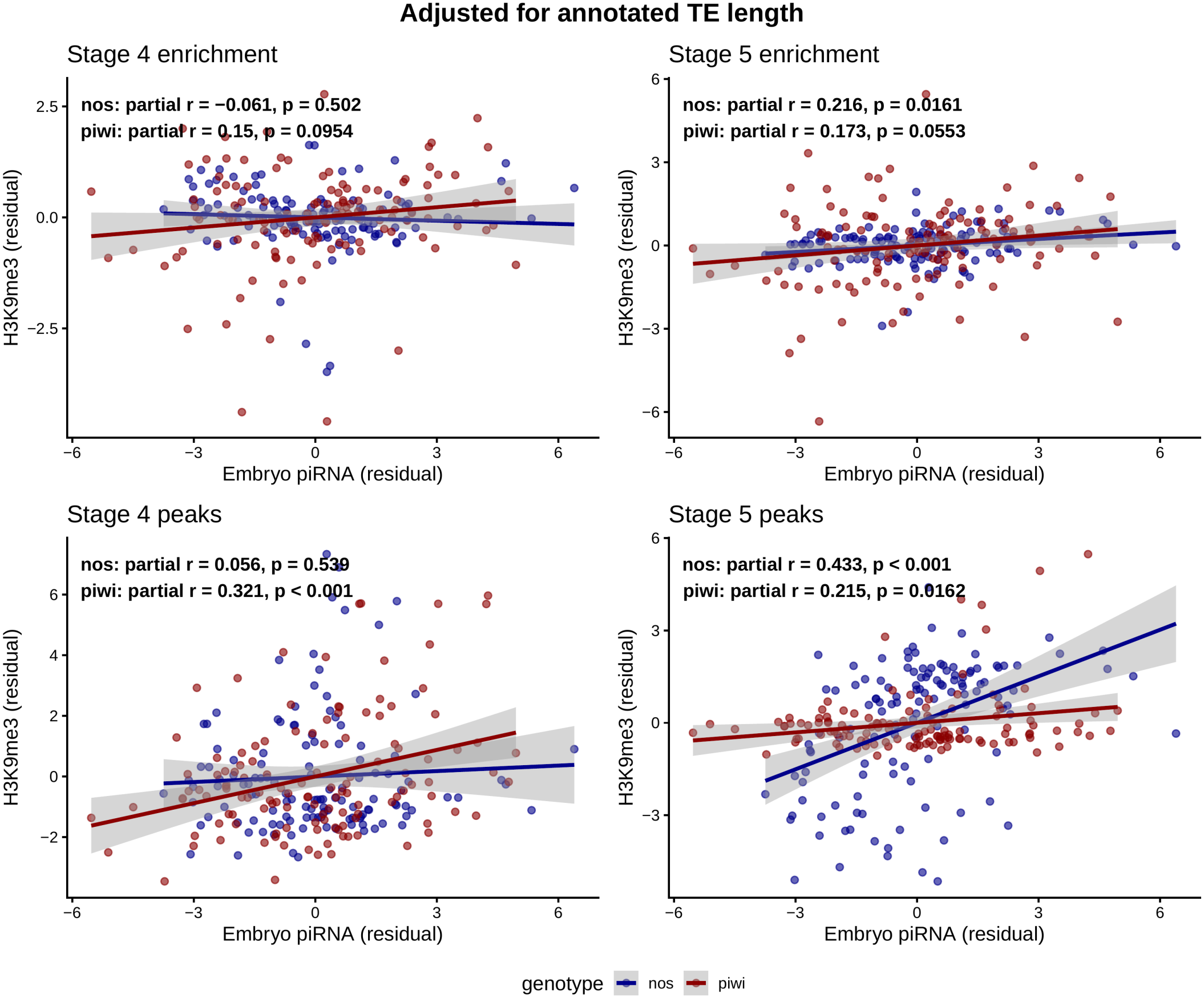
TE-family piRNA abundance and embryonic H3K9me3 Adjustment for annotated TE length. The same four comparisons as in Figure S11 are shown after adjustment for annotated TE length. The residual plots report partial correlations and P values separately for each genotype.

**Figure S13.**
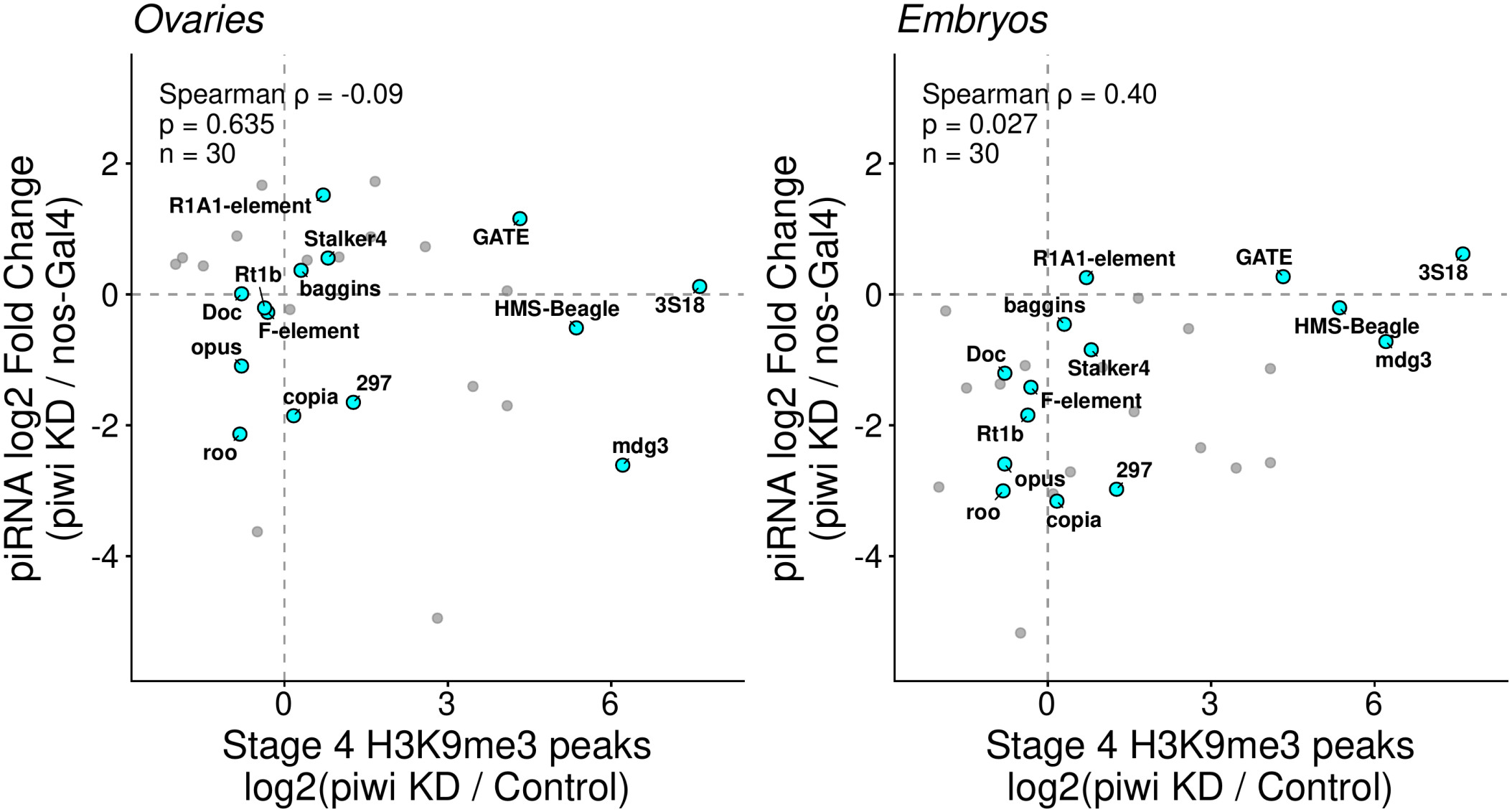
piRNA changes and stage-4 peak-number changes. Each point is one of the 30 TE families with stage-4 peaks. The horizontal axis shows the log₂ fold change in stage-4 H3K9me3 peak number (knockdown/control), and the vertical axis shows the knockdown-to-driver-control log₂ fold change in ovarian (left) or egg (right) piRNA abundance. Cyan marks the 14 peak-rich families from Figure 3A. The panels report Spearman’s ρ and nominal P values.

**Figure S14.**
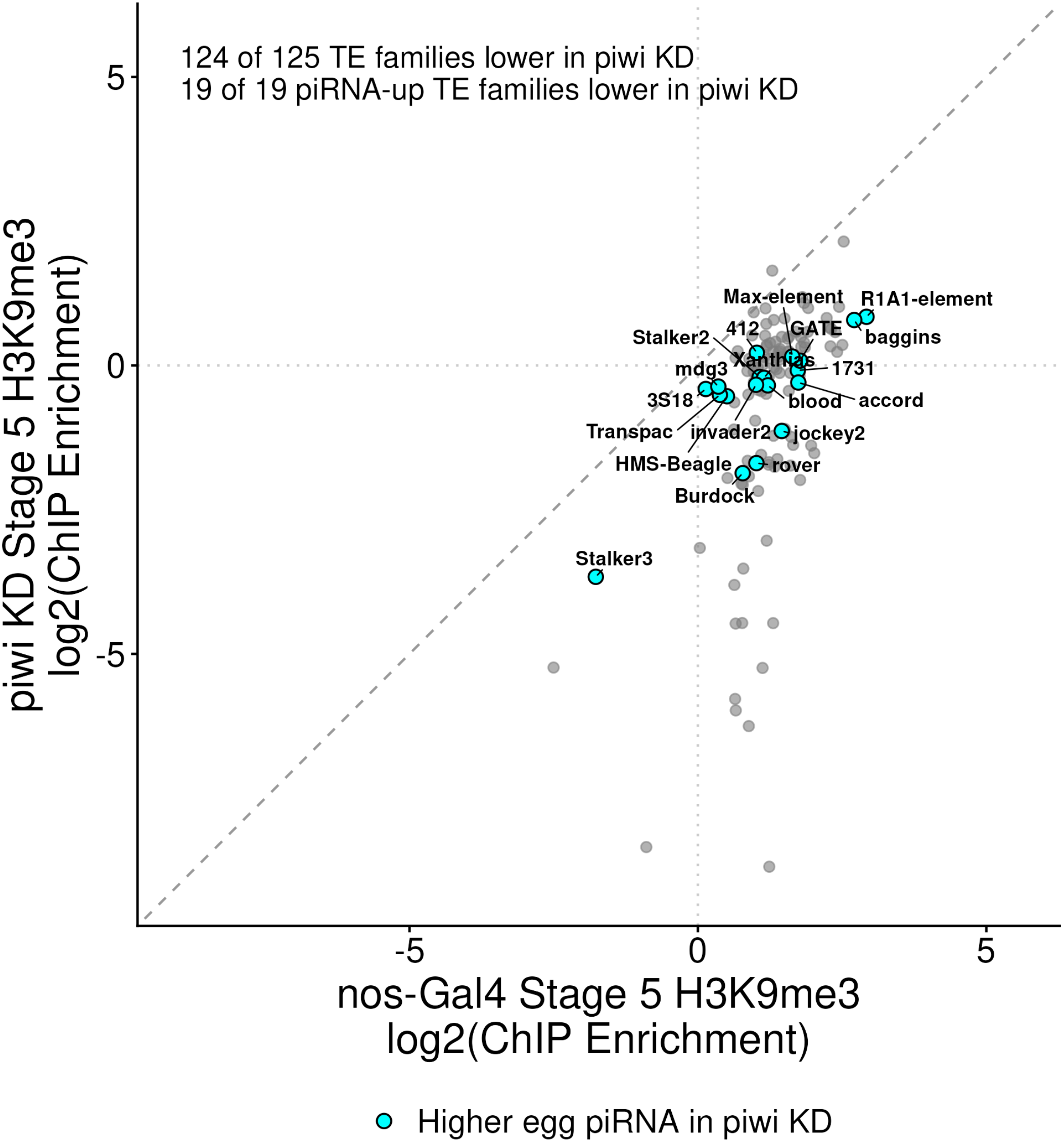
Stage-5 H3K9me3 in knockdown versus driver-control embryos. Each point represents a TE family. The dashed line indicates equal enrichment. 124 of 125 families fall below the line, including all 19 families with higher egg piRNA abundance after knockdown (cyan).

**Figure S15.**
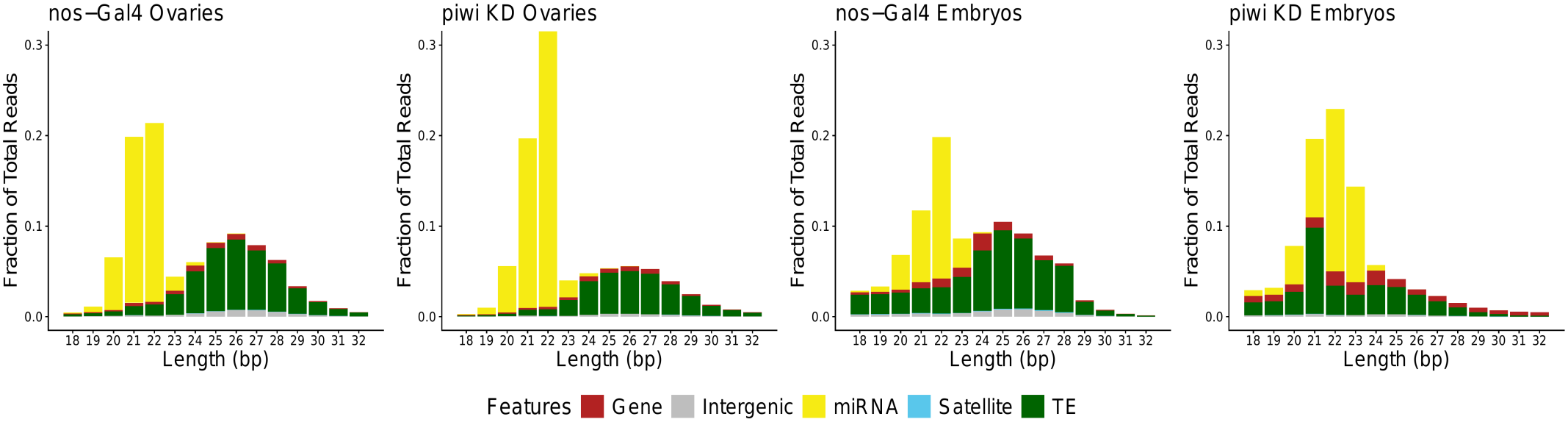
Size distribution of small RNAs in ovaries and unfertilized eggs. Fraction of total reads at each length (18–32 nt) in driver-control and piwi-knockdown samples, colored by the feature each read maps to.

**Figure S16.**
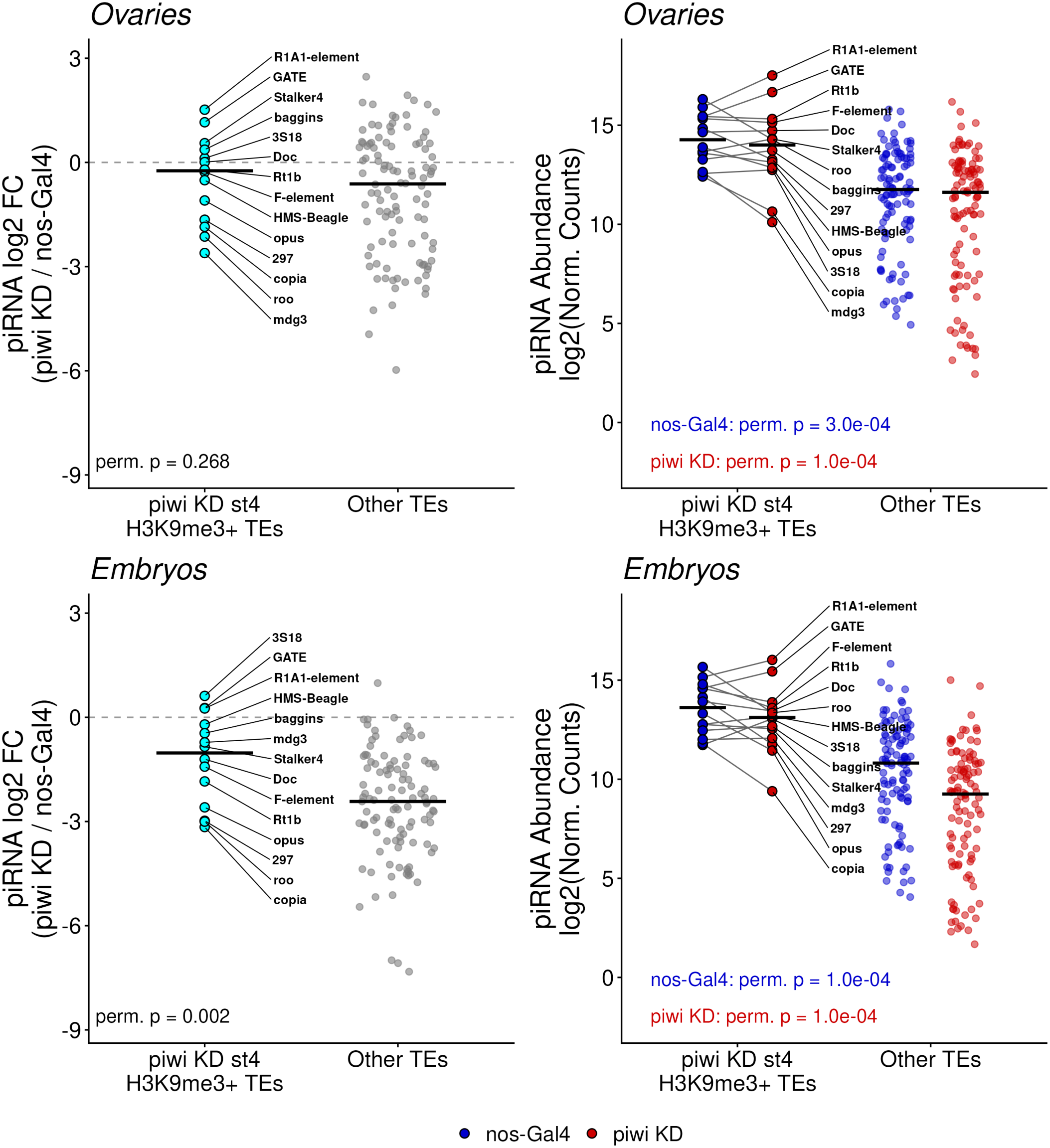
piRNA fold change and abundance for peak-rich TE families in ovaries and unfertilized eggs. Left, knockdown-to-driver-control log₂ fold change in piRNA abundance for the 14 TE families with stage 4 H3K9me3 peaks from Figure 3A and the remaining TEs, in ovaries (top) and unfertilized eggs (bottom). Right, normalized piRNA abundance for the two family sets in each genotype; lines connect the same family across genotypes. Black bars mark medians. P values come from one-sided permutation tests with 10,000 random family sets of the same size.

**Figure S17.**
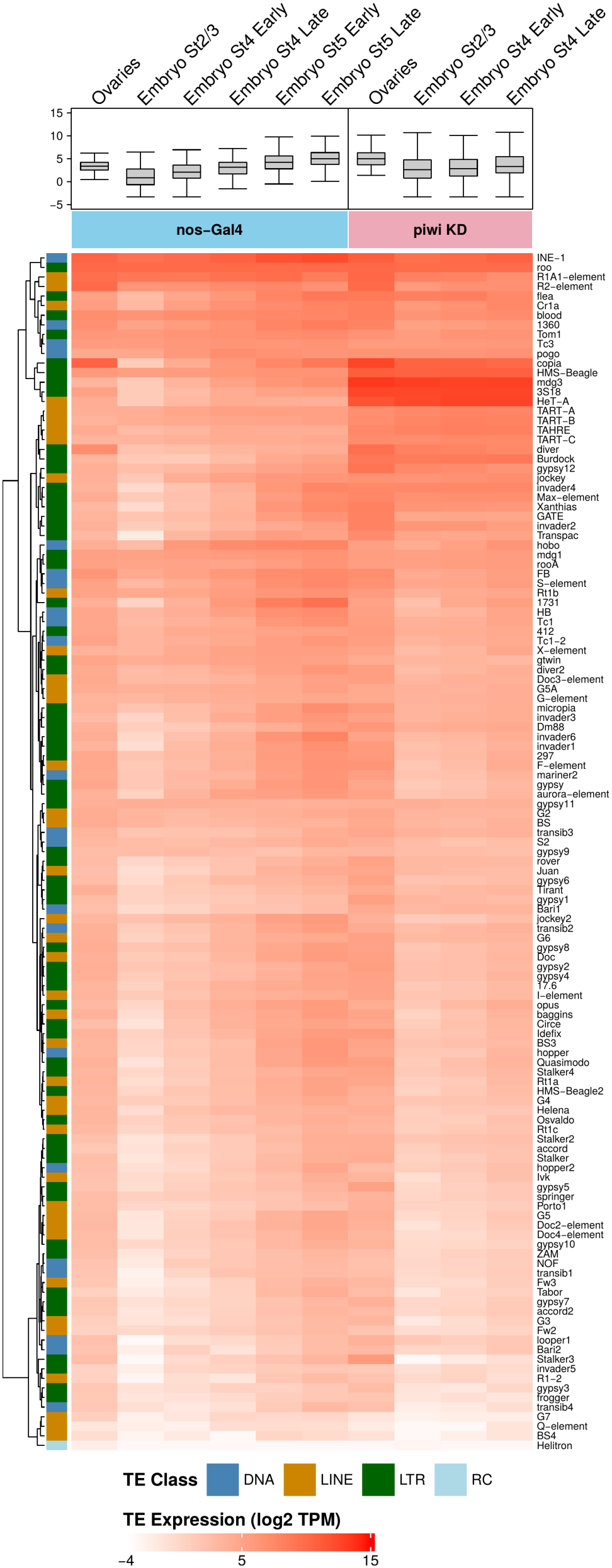
TE RNA abundance across ovaries and staged embryos. TE-family RNA abundance (log₂ TPM) in ovaries and staged embryos from driver controls and maternal knockdowns. The control series extends through late stage 5. The knockdown series ends at late stage 4. The side bar indicates TE class.

**Figure S18.**
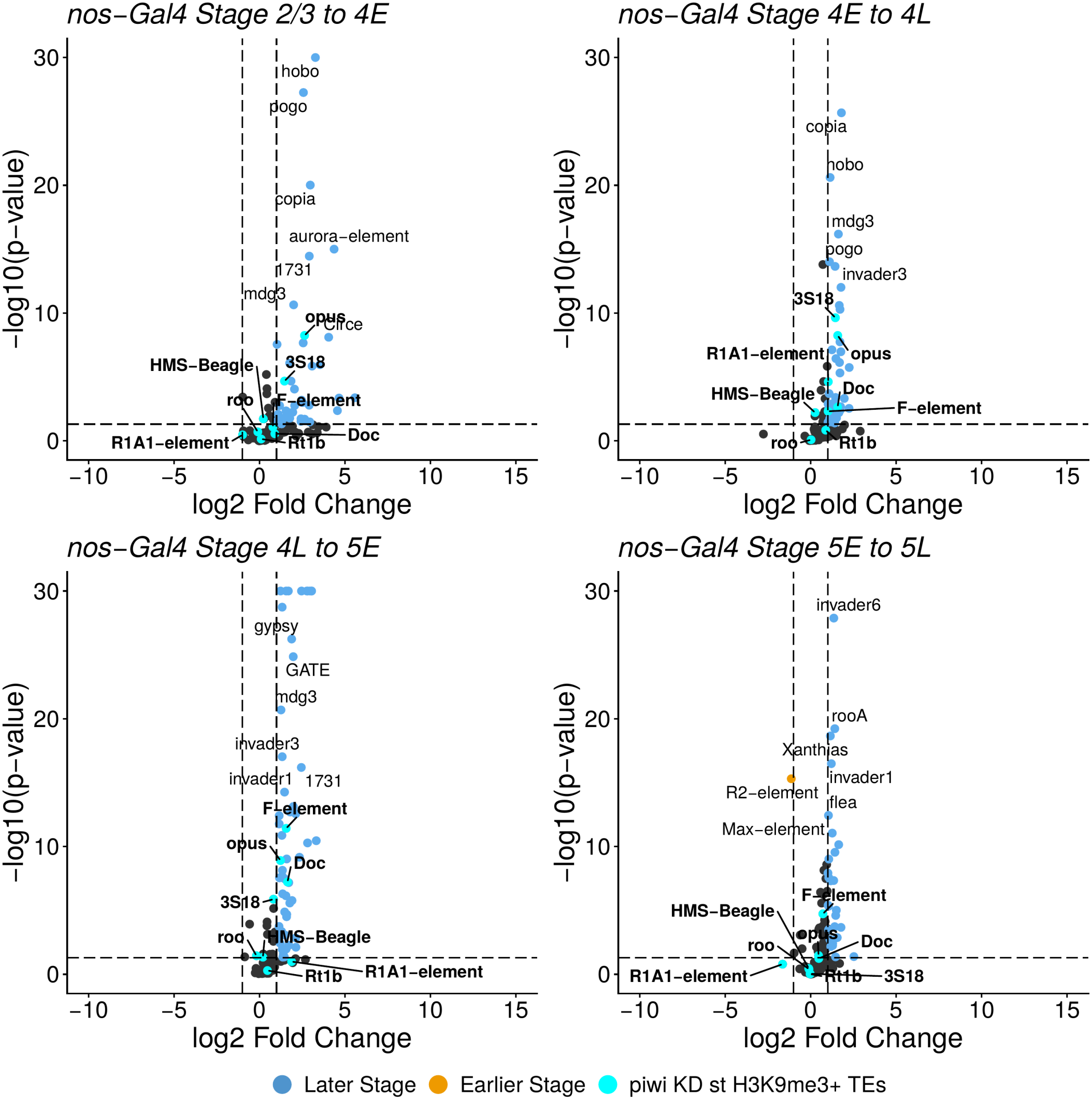
Developmental changes in TE RNA in driver controls. TE RNA fold changes between successive stages from stage 2/3 through late stage 5 in driver controls. Blue and orange identify families with higher abundance at the later and earlier stage, respectively. Cyan identifies the families highlighted in Figure 3A.

**Figure S19.**
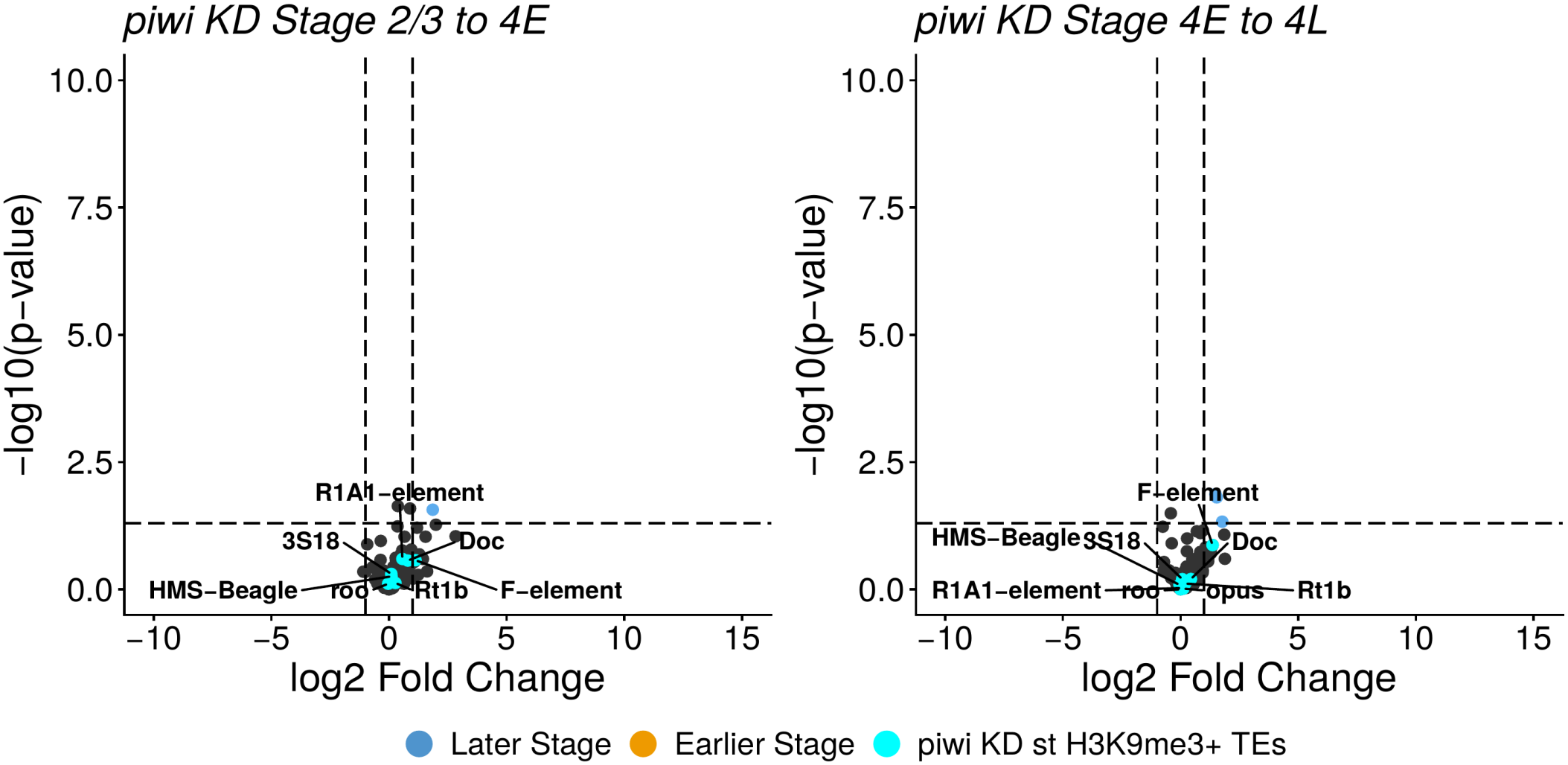
Developmental changes in TE RNA after maternal *piwi* knockdown. TE RNA fold changes from stage 2/3 to early stage 4 and from early to late stage 4 in knockdowns. Blue and orange indicate higher abundance at the later and earlier stage, respectively. Cyan identifies the families highlighted in Figure 3A.

**Figure S20.**
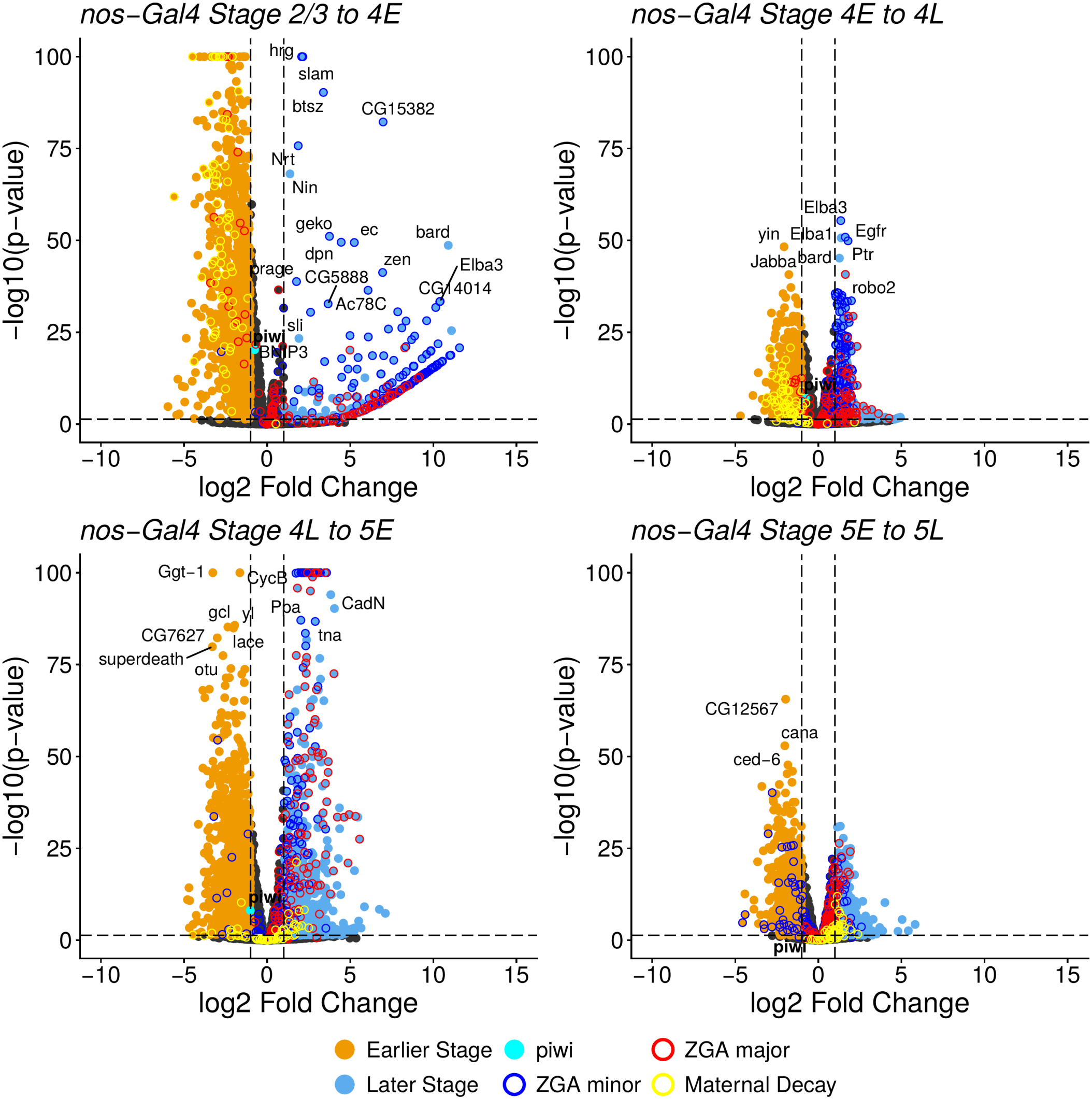
Developmental changes in host-gene expression in driver controls. Gene-expression changes between successive stages from stage 2/3 through late stage 5 in driver controls. Blue and orange mark genes with higher abundance at the later and earlier stage, respectively.

**Figure S21.**
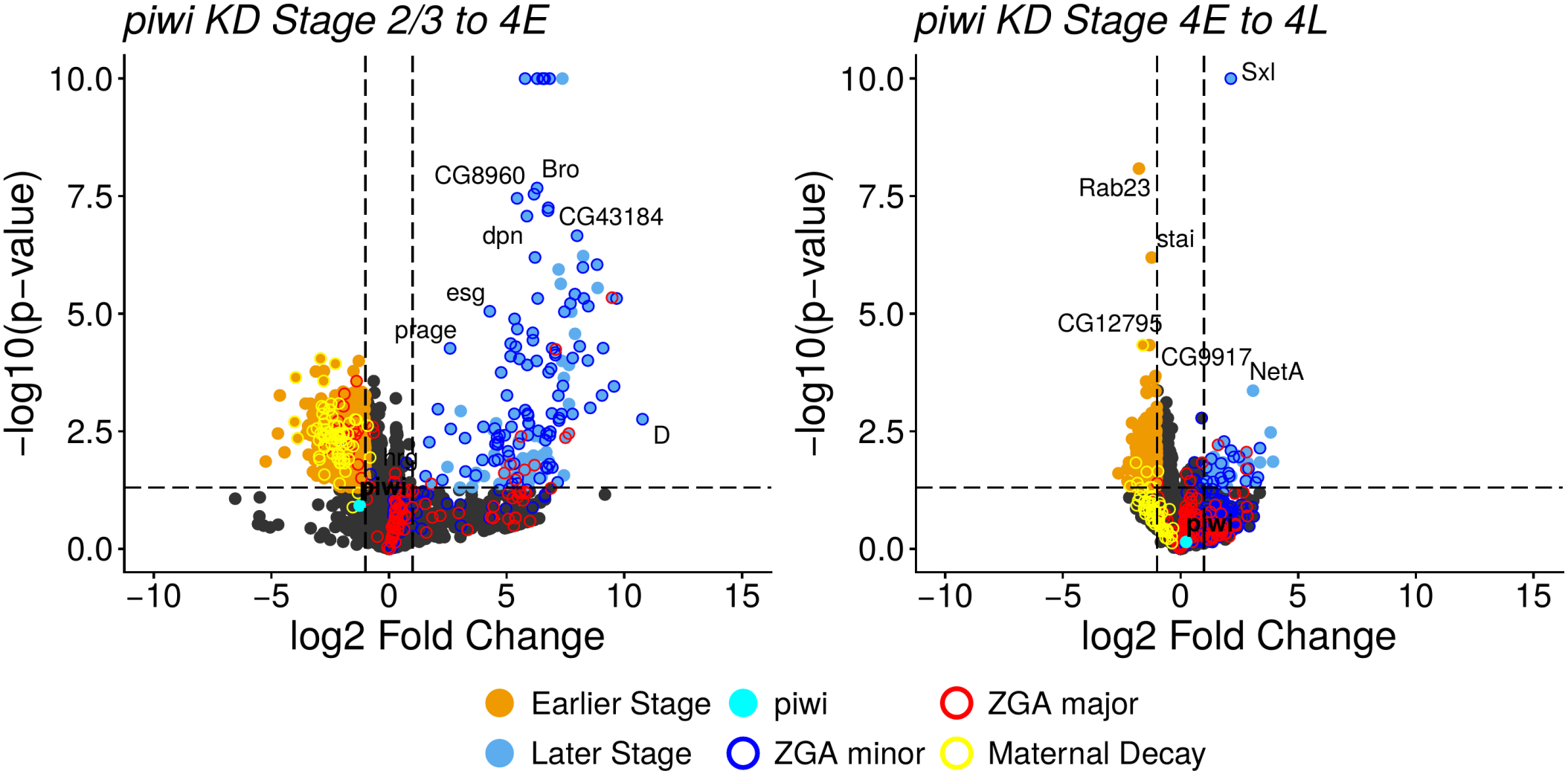
Developmental changes in host-gene expression after maternal *piwi* knockdown. Gene-expression changes from stage 2/3 to early stage 4 and from early to late stage 4 in knockdowns. Blue and orange mark higher abundance at the later and earlier stage, respectively. The cyan point marks *piwi*.

**Figure S22.**
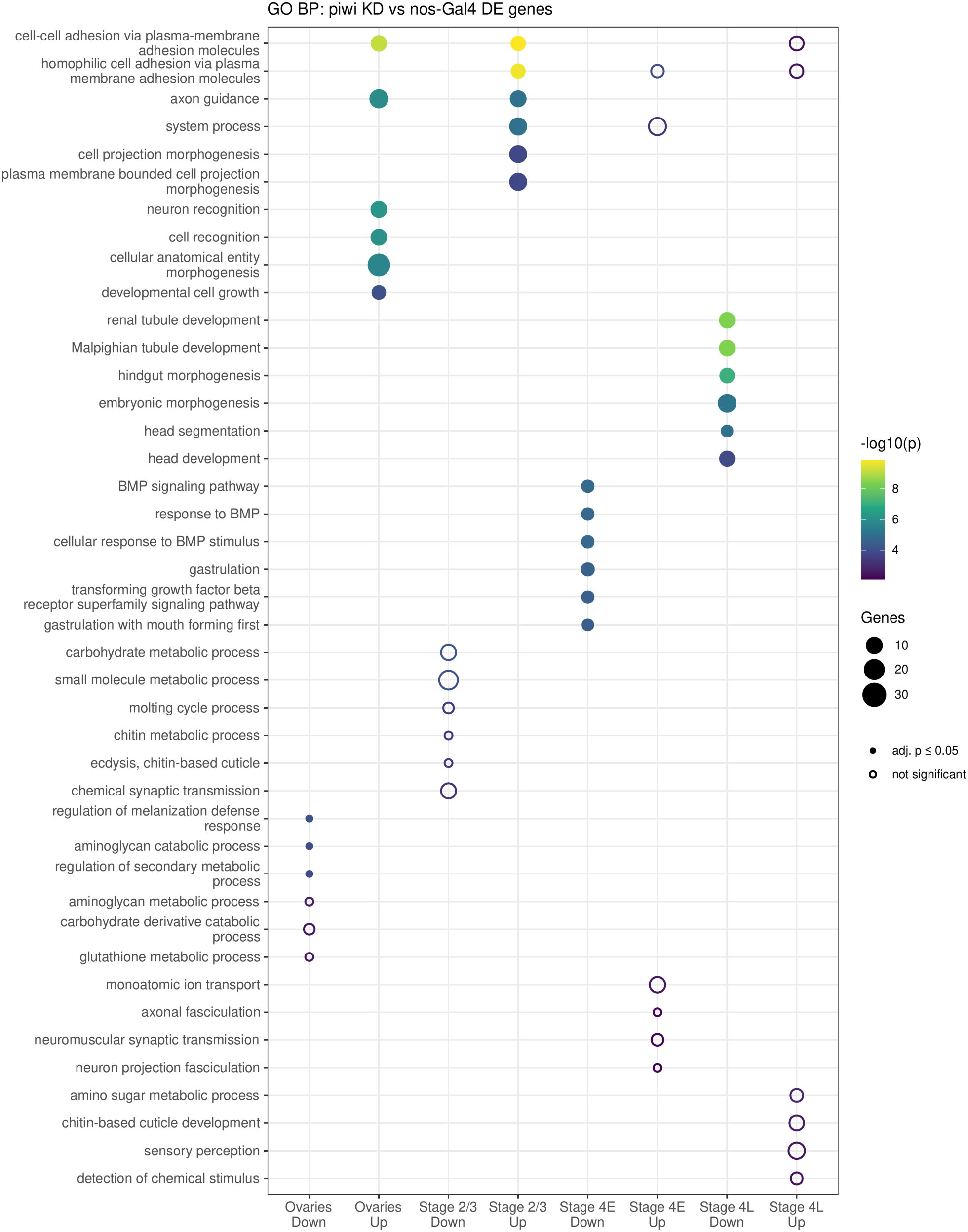
Biological processes enriched among differentially expressed genes. Gene Ontology biological processes enriched among genes with lower or higher RNA abundance after knockdown, by tissue and stage. Dot size indicates gene count and color indicates −log₁₀(P). Filled symbols denote adjusted P ≤ 0.05. Open symbols denote nonsignificant terms.

**Figure S23.**
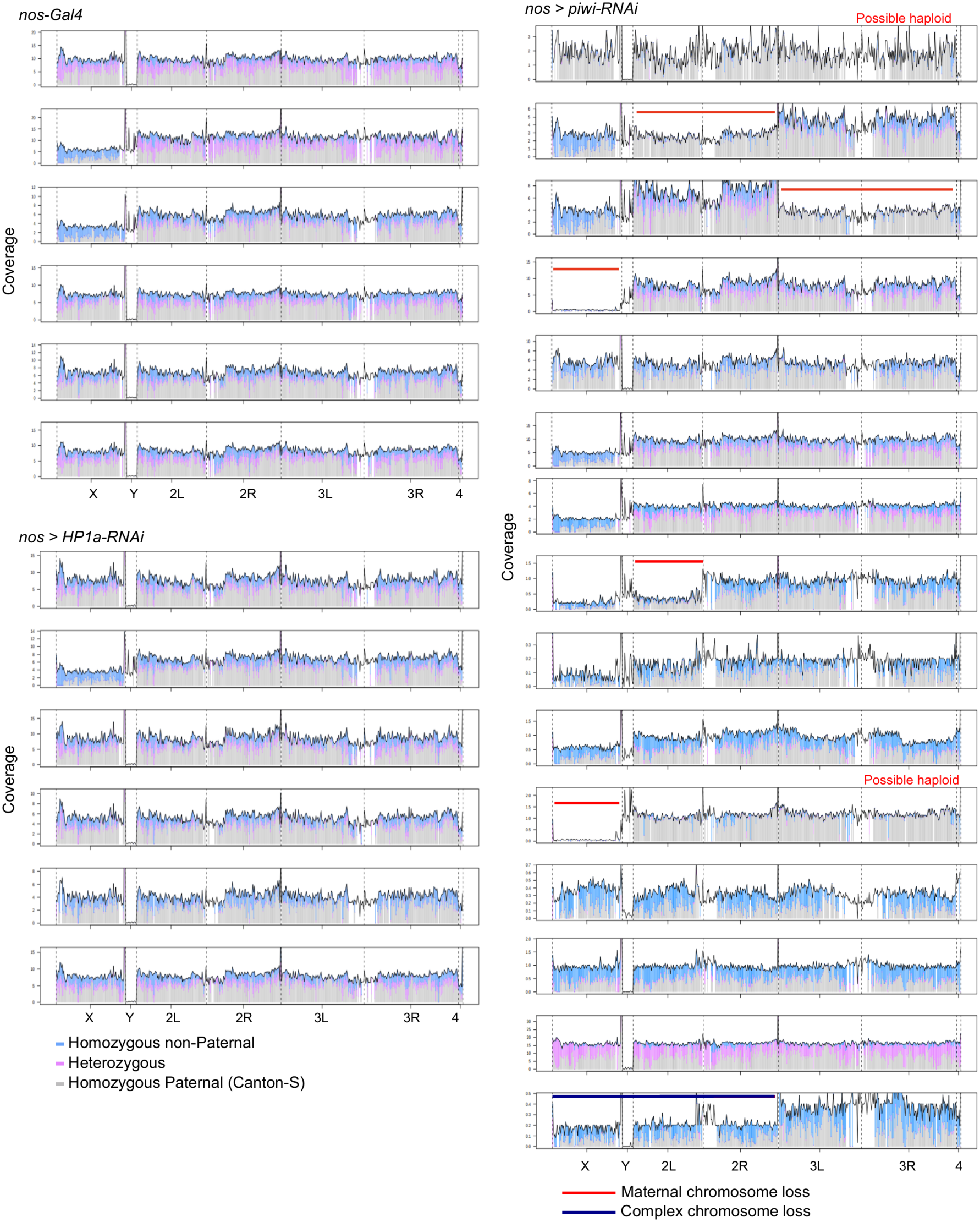
Chromosome coverage and SNP profiles in individual embryos. Each row shows a single embryo. Profiles are grouped by genotype (six driver controls, six HP1a knockdowns, and 15 *piwi* knockdowns). Read coverage is shown along the chromosomes with homozygous paternal, heterozygous, and homozygous nonpaternal SNP calls. Colored bars indicate the inferred parental origin of chromosome or arm losses. Profiles scored as possibly haploid are marked separately.

## Supplementary tables

**Table S1.** Reduction of piwi RNA after maternal germline knockdown. DESeq2 log₂ fold change and adjusted P value for piwi in maternal piwi knockdown relative to nos-GAL4 driver controls. Negative values indicate lower abundance in the knockdown.

| **Sample** | **log<sub>2</sub> fold change** | **Adjusted P** |
|---|---|---|
| Ovaries | −2.34 | 1.2 × 10<sup>−104</sup> |
| Embryos, stage 2/3 | −2.95 | 2.7 × 10<sup>−5</sup> |
| Embryos, early stage 4 | −3.43 | 3.3 × 10<sup>−44</sup> |
| Embryos, late stage 4 | −2.43 | 1.3 × 10<sup>−22</sup> |

**Table S2.**
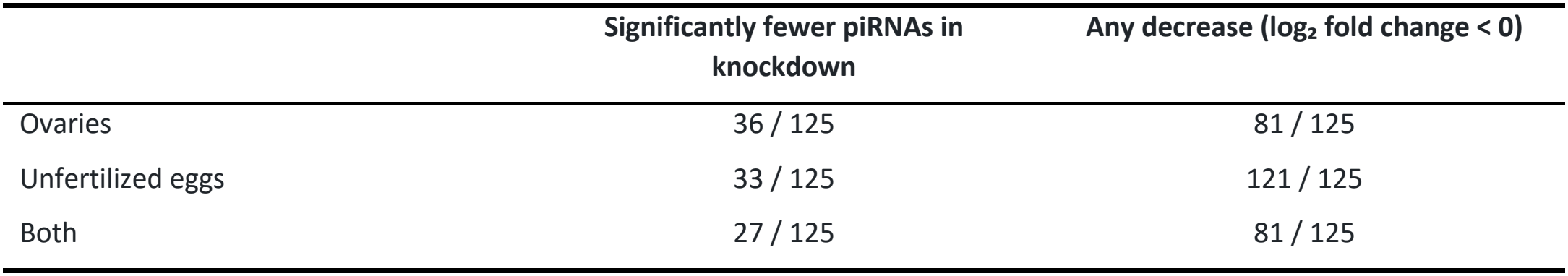
TE families with fewer complementary piRNAs after maternal piwi knockdown. Number of the 125 annotated TE families with significantly fewer piRNAs in the knockdown than in driver controls (adjusted P ≤ 0.05 and log₂ fold change ≤ −1), and with any decrease (log₂ fold change < 0), in ovaries and unfertilized eggs. Both, families meeting the criterion in both ovaries and eggs.

